# Methane mitigation using oxygen-releasing additives: Effect of grass composition and frequency of additive application

**DOI:** 10.64898/2026.12.23.776548

**Authors:** Alejandra Carolina Villa-Montoya, Camilla Thorn, Paul Abberton, Sandra O’Connor, Andrew Bartle, Ruairi Friel, Vincent O’Flaherty

**Affiliations:** Microbial Ecology Laboratory, School of Biological and Chemical Science and Ryan Institute, University of Galway, University Road, Ireland; RumenTech GlasPort Bio Ltd, Business Innovation Centre, University of Galway, Galway, Ireland

**Keywords:** Digestibility, Dual flow continuous culture system, Fermentation, Grass, qPCR, Season

## Abstract

Safe and efficient CH_4_-mitigating feed additives, particularly those suitable for diverse production systems with consistent performance year-round, are essential for improving the sustainability of livestock agriculture. To this end, oxygen releasing additives (ORA: MgO₂ and CaO₂) were evaluated in vitro using beef rumen fluid in three experiments: 1) Effect of increasing the application of ORA on hydrolysis, fermentation, and CH₄ production, 2) Changes in the CH₄ mitigation using grass harvested in different seasons, and 3) Carbon and hydrogen balance during the CH₄ mitigation with CaO_2_. In experiment 1, both CaO₂ and MgO₂ increased sugar concentration (control: 0.4-0.7 and treated: 0.9-1.0 g L^-1^) and VFA production (1.7-12.6%). MgO₂ reduced phenol solubilization by 39%. CH₄ mitigation was 77% with CaO₂ and 27% with MgO₂ after 9 doses in 21 days. In experiment 2, a CH₄ reduction between 61% and 93% was achieved with grass from different seasons, negatively correlating the CH_4_ reduction with acid detergent fibre content in the grass. In experiment 3, the change in the carbon and hydrogen balance in continuous cultures using CaO₂ was verified, with higher hydrogen and lower CH₄ production in the last fermenters and an increase in the gene copy for bacteria (control: 3.2x10^10^ and treated: 4.8x10^10^ copies mL^-1^).

## 1. INTRODUCTION

The agricultural sector is responsible for 10% of EU greenhouse gas emissions (GHG) [1], with methane (CH₄) being of particular concern due to its potent warming potential [2]. In agriculture-dominant economies such as Ireland, CH₄ is a particular issue where the agricultural sector produces approximately 64% of CH₄ emissions [3]. In 2022, Ireland reduced CH₄ emissions by 1.9%, however, more solutions are required to meet the EU targets of a 55% decrease in GHG emissions by 2050.

Cattle are responsible for 62% of livestock produced GHG emissions via the microbially driven process of producing rumen enteric CH₄ emissions (EMEs) [4]. Diverse strategies for EME mitigation have been studied, with feed additives being one of the most promising [5], due to their easy implementation and high efficiency. For example, feed supplementation with the seaweed *Asparagopsis taxiformis* reduced CH₄ by 49% in vitro [6] to 80% in vivo [7]. However, feasibility of full-scale production, dosage rate and potential of toxic residues remain [8]. In addition, 30% CH₄ reductions have been achieved using 3-nitrooxypropanol (3-NOP; Bovaer) in animal trials [9], but 3-NOP is rapidly metabolised and perhaps not suited to all growing systems [10].

Recently, the application of oxygen releasing additives (ORA), including calcium peroxide (CaO₂) and magnesium peroxide (MgO₂) have been shown to effectively reduce EMEs, both in vitro [11] and in vivo [12]. Using the RUSITEC system, the application of MgO₂ reduced CH₄ production from beef rumen fluid by 25%, while not affecting fermentative or digestibility parameters [13]. In finishing beef cattle, CaO₂ mixed with coarse ration or in pellet form, reduced the daily CH₄ between 17% and 29% in a dose dependent manner with no impact on feed efficiency [12].

These ORAs reduce EMEs through mechanisms including the formation of oxidative radicals and changes to the rumen oxidative redox potential (ORP), specifically an increase in ORP following oxygen release (Hjorth et al., 2012). CH₄ production occurs between -175 to - 400 mV while fermentative production of VFAs occurs between -100 to -225 mV [14]. Therefore, rumen ORP serves as a parameter which can be harnessed for CH₄ mitigation through delivery of adequate doses of ORAs to marginally increase ORP and thus reduce CH₄ production indirectly without negatively impacting other biochemical processes.

To date, these ORAs have been studied in the context of silage and/or concentrate fed ruminants, however, between 65% and 95% of Ireland’s agriculture utilizes pasture-based grass for ruminant feed [15]. Pasture based diets pose a unique set of feed characteristics due to alterations in seasonal conditions, fertiliser management, weed control, stage of growth, species, and age of the plant [16,17]. As such, ORAs should be assessed for such feed systems.

In addition, the effect of the increase in the application of ORAs from individual to several doses on fermentative parameters of rumen ecosystems has not been evaluated. Some authors observed that some methanogens are less affected for feed additives or have specific niches, making possible CH₄ production and additive failure after a while (Duin et al., 2016). However, Ungerfeld (2015), posed that rumen microbial communities can adapt to long-term CH₄ inhibition through the activation of alternative metabolic pathways to incorporate H₂ into other products. Therefore, it is important to separately study the impact of ORAs in biological process of hydrolysis, fermentation and CH₄ production, taking into consideration the different mode of actions between slow-release additives such as MgO₂ and CaO_2._

One approach is the metabolic hydrogen and carbon balance [18]. Studies by Ungerfeld (2015) has verified that this information enables a deeper understanding of the effect of additives for CH₄ mitigation on substrate degradation, product synthesis and potential biochemistry pathways. This guarantees continuity in the tight network that the rumen microbial consortium uses to transfer electrons and identify specific pathways that are thermodynamically favourable. A more efficient application of ORAs in ruminants can be developed with this holistic knowledge, mainly from the point of view of selecting better conditions for animal welfare.

Therefore, the objective of this research was to evaluate the impact of seasonal changes in grass composition and the application frequency of ORAs during the CH₄ mitigation using in in-vitro systems in both batch and continuous modes. Three experiments were performed to evaluate the following hypotheses: i) The biological processes of hydrolysis and acidogenesis are not affected by increasing the application of ORAs despite a reduction in methanogenesis (Experiment 1), ii) the extent of CH₄ mitigation using ORAs is affected by changes in the grass characteristics during different seasons (Experiment 2), and iii) ORAs change the carbon and hydrogen balance in in-vitro rumen ecosystems (Experiment 3).

## 2. MATERIAL AND METHODS

### 2.1. Grass collection and characterisation

Perennial ryegrass samples were collected for autumn and silage for winter (20/10/2023) at an agricultural research facility (Teagasc Grange; 53.52187, -6.65247) and spring (Experiment 2: 26/04/24 and Experiment 3: 13/03/2025) and summer (18/07/2024) grass was collected from a second facility (Teagasc Athenry; 53.287801, -8.778774). Samples consisted of fresh grass grown under field conditions, normally utilized as feed for grazing cattle where samples were taken approximately 28 days after grazing. Grass samples were cut, transported in plastic bags, and frozen at -20°C until use. Samples were analysed by Celignis Analytical (Limerick, Ireland, www.celignis.com) to determine the lignocellulosic composition (glucan, xylan, mannan, Klason lignin, acid-soluble lignin, extractives), elemental composition (C, H, H, N, S and O), major (Al, Ca, Fe, Mg, Na, P, K, Si and Ti) and minor elements (Rs, Cd, Co, Cr, Cu, HG, Mn, Mo, Ni, Pb, Sb, V and Zn) and ash. Grass and grass silage samples were dried at 55-60°C using a hot air-drying oven until constant weight and crushed for 30 seconds using a grinder (particle size <5mm) before their use in the different experiments.

### 2.2. Rumen fluid collection

Rumen fluid was collected from three male, fistulated Aberdeen Angus Cross beef cattle, located at Teagasc Grange Animal Bioscience Research Centre, Co. Meath. The animals were cared for in line with the Teagasc Animal Ethics Committee guidelines. All procedures were approved by the Health Product Regulatory Authority (AE19132/P113), conducted under the European Directive 2010/63/EU and S.I. No. 543 of 2012. The animals weighed between 962 and 1065 kg and were daily fed with 15 kg silage and 1.5 kg meal and ad lib hay. Representative samples of rumen fluid were taken using the fistula from all depths of the rumen before the first meal. Rumen fluid was transported in thermal flasks to the laboratory, where the samples were sieved (pore size 200 µm) and immediately added to the different experiments, keeping the conditions anaerobic with N₂CO₂ gas.

### 2.3. Experiment 1: Effect of the increase in the additive application on the rumen biological processes

Semi-continuous, in-vitro experiments were performed in quadruplicate using 250 mL glass bottles, with 100 mL of rumen fluid, 100 mL of anaerobic buffer following the procedure described by Weller & Pilgrim (1974) (including 0.9 mg L^-1^ resazurin and 200 mg L^-1^ cysteine), to which 12.5 g DM-dry matter-L^-1^ of summer grass was added in nylon bags (10 μm pore size; Ankom). Doses of 2.25% CaO₂ (2.25 g CaO₂ (100 g DM)^-1^) were applied every Monday, Wednesday, and Friday until reaching 3, 6, or 9 doses for three weeks (3 doses week^-1^). Control cultures with no addition of CaO₂ were included. Bottles were sealed with rubber stoppers and screwcaps, the headspace was flushed with gas N₂CO₂ for 5 min, and incubated shaking at 37°C and 110 rpm for 3 weeks. The bottles were opened for CaO₂ addition, and the headspace was flushed for 5 min using gas N₂CO₂. Every Monday, the bottles were opened under gas N₂CO₂, the grass bags replaced for new ones, 100 mL of the liquid collected for analysis and replaced with fresh buffer, and the headspace flushed with gas N₂CO₂ for 5 min. The procedure was repeated using MgO₂ as an ORA using the MgO₂ complex (24-28% corresponded to MgO₂) in a proportion of 0.84% (0.84 g MgO₂ complex (100 g DM)^-1^), to match the amount of O₂ in the CaO₂ (0.012 g O₂ g DM^-1^).

For biogas and CH_4_ production, changes in the headspace pressure were monitored using a manometer (LEO1, KELLER Druckmesstechnik AG, Switzerland) and gas samples were taken Mondays, Wednesdays, and Fridays to determine the gas composition using gas chromatography using the method described by [19].

Sacrificial cultures were prepared at the beginning of the experiment to determine the starting ORP (oxidation-reduction potential), pH, total and volatile solids (TS and VS), reducing sugars, total phenols, VFAs (volatile fatty acids), and DM. The same analyses were performed with the 100 mL weekly samples collected from the cultures, performing the ORP, pH, DM, TS and VS the same day of collection. Reducing sugars and VFAs were analysed from samples stored at -20°C. For the ORP, an ex-situ probe (Orion Dual Start; Thermo Scientific) was used. TS, VS, and pH were determined using the Standard Methods for the examination of water and wastewater [20]. Total phenols were quantified following the protocol of Buchanan & Nicell (1997), using phenol (>99% purity) for the calibration curve preparation. VFA content was quantified using gas chromatography (GC, Varian 450 Gas Chromatograph) according to Nzeteu et al. (2018). Nylon feed bags were washed until all the biofilm was removed, and dried to constant weight using a forced air oven at 55-60°C. DM disappearance (DMD) was determined as the difference between the weight of the nylon bags at the beginning and end of every week.

### 2.4. Experiment 2: Methane mitigation using grass from different seasons

In vitro, batch experiments were performed in quadruplicate using the same experimental procedure as experiment 1 (section 2.3), however the feed consisted of 12.5 g DM L^-1^ grass from autumn, spring, or summer and grass silage for winter (Section 2.1) and added to the bottles together with 2.25% CaO₂. Control cultures without the CaO₂ additive were included. ORP was monitored over 48 h, taking 1.5 mL samples from the bottles using a syringe. Biogas production was measured by determining the volume displaced by volumetric syringes. Biogas removed was used to quantify the CH₄ production using gas chromatography using the GC CP-800 Varian Inc. (USA), equipped with a flame ionization detector and a flow rate of 25 mL min^-1^ of N_2_ as a carrier gas.

### 2.5. Experiment 3: Hydrogen and carbon balance using continuous cultures

Four 1.8 L dual flow continuous culture systems (DFCC, Fig. 1) with a working volume of 875 mL were used, as described by Wenner et al. (2021). Each DFCC was inoculated with 875 mL rumen fluid, while flushing with N_2_ gas. Fermenters were kept at 39°C, with agitation at 50 rpm, constant anaerobic buffer (following preparation of Weller & Pilgrim (1974)) pump at dilution rate of 16.5% h^-1^, and a solids retention of 5.5% h^-1^. Tedlar gas bags (5 L) were attached to each fermenter for biogas collection and fermenters were fed once per day with 16 g DM L^-1^ of spring grass from day 1 to 4 and 8 g DM L^-1^ from day 5 to 11. Reduction of the feeding rate was applied to allow adequate agitation of the system. Two reactors were operated under control conditions and two treated with 2.25% CaO₂ every Monday, Wednesday, and Friday (3 times week^-1^). During the addition of grass and/or CaO₂, the fermenter was opened under constant flushing with N_2_ gas. During the adaptation phase (day 1 to 7), 1.5 mL liquid samples were taken from the fermenters for ORP measurement immediately after feeding and supplementation with CaO₂ time. During the sampling phase (days 8 to 11), ORP was measured before feeding and CaO₂ supplementation. Biogas production was determined daily by measuring the volume in the gas bags using the water displacement method, before which gas samples were taken from the gas bags and headspace to quantify the gas composition using GC [19] for CH₄, and H₂ production.

**Fig. 1:**
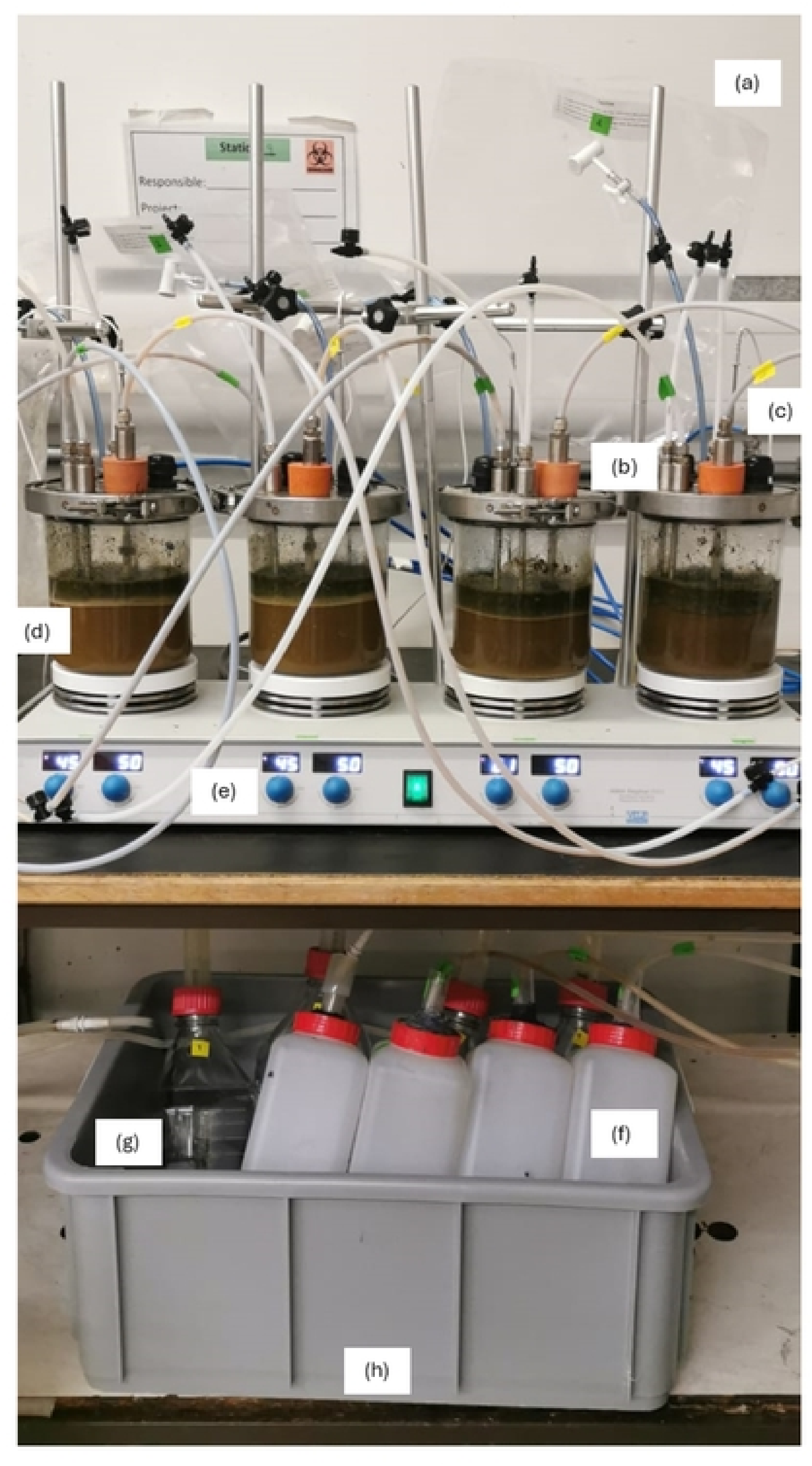
Dual flow continuous culture system (DFCC) used for Experiment 3. (a) Bags for gas collection, (b) Line to pump in artificial saliva, (c) Line to pump out effluent, (d) fermenters, (e) hot plates for temperature and agitation control, (f) bottles for the effluent collection, (g) bottles hermetically closed for the overflow collection, (h) water bath at 8-10°C.

Samples from overflow and effluent volumes were collected 24 h after feed and/or additive delivery and mixed for the determination of pH, TS, VS, DMD, and VFA using the methods described in section 2.3. Additionally, ammonium, ethanol, D-lactic acid, and L-lactic acid content were measured using the Gallery TM Plus Discrete Analyzer. The same analyses were performed on samples from the fermenters at the beginning and end of the experiment. Information collected was used to calculate carbon and hydrogen balance according to Ungerfeld & Newbold (2018).

### 2.6. DNA extraction and qPCR

Rumen fluid from the beginning of experiment 3, effluents from the fermenters during sampling time, and fermenters at the end of the experiments were sieved (200 µm), centrifuged at 14,000 rpm for 10 min, and the pellets were flash-frozen using liquid nitrogen and stored at -80°C until use. For DNA extraction, the QIAGEN DNeasy PowerSoil Pro Kit was used. Before the DNA extraction, the pellets were resuspended in 250 µL of PBS buffer (Phosphate-Buffered Saline, tablets Sigma-Aldrich), then immediately crushed under liquid nitrogen, with a disinfected mortar and pestle [22], and finally added to the lysis tube (250 µL). Extracted DNA was resuspended in 50 µL of DNase-free water and stored at -80°C. The quality of the DNA was verified using gel electrophoresis (1% agarose), and DNA was quantified using a Qubit fluorometer (Invitrogen, USA). DNA samples were normalised to 2 ng µL^-1^ (for bacteria) and 4 ng µL^-1^ (for archaea, fungi, and protozoa) before performing quantitative polymerase chain reaction (qPCR) analysis.

Anaerobic bacteria and fungi were quantified using the assays of Denman & McSweeney, (2006) targeting the 16S rRNA and the ITS1 gene respectively, with all primers detailed in Table 1S (Supporting Information). Methanogenic archaea were quantified using the mcrA gene [24] while protozoa were quantified using the 18S rRNA gene [25].

**Table 1:** Characterization of perennial ryegrass from Autumn (October 2023), Spring (April 2024), Summer (September 2024) and silage from Winter (October 2023).

|  | ***Parameter (%DM)*** | **Autumn** | **Spring** | **Summer** | **Winter** |
|---|---|---|---|---|---|
| *Elemental composition* | Carbon | 44.17 | 46.32 | 45.28 | 48.52 |
|  | Hydrogen | 5.43 | 5.90 | 5.70 | 5.42 |
|  | Nitrogen | 4.08 | 3.99 | 2.65 | 2.73 |
|  | Sulphur | 0.30 | 0.30 | 0.28 | 0.18 |
|  | Oxygen | 34.97 | 35.10 | 39.57 | 35.56 |
|  | Ash | 11.06 | 8.39 | 6.51 | 7.59 |
| *Major elements* | Iron | 0.036 | 0.047 | 0.013 | 0.012 |
|  | Sodium | 0.078 | 0.100 | 0.000 | 0.000 |
|  | Silicon | 0.021 | 0.029 | 0.023 | 0.070 |
| *Minor elements* | Chromium | 0.000 | 0.001 | 1.000 | 0.001 |
|  | Copper | 0.001 | 0.002 | 2.000 | 0.002 |
|  | Manganese | 0.005 | 0.018 | 3.000 | 0.003 |
|  | Molybdenum | 0.002 | 0.001 | 4.000 | 0.001 |
|  | Nickel | 0.000 | 0.001 | 5.000 | 0.000 |
|  | Zinc | 0.003 | 0.004 | 6.000 | 0.003 |
|  | Other minor elements | 0.033 | 0.029 | 0.006 | 0.019 |
| *Lignocellulosic composition* | Total Sugars | 36.09 | 28.06 | 38.47 | 44.88 |
|  | Glucan | 22.02 | 16.95 | 22.26 | 26.87 |
|  | Xylan | 9.08 | 6.70 | 12.03 | 13.50 |
|  | Mannan | 0.28 | 0.19 | 0.17 | 0.17 |
|  | Arabinan | 2.85 | 2.61 | 2.68 | 2.97 |
|  | Galactan | 1.53 | 1.37 | 1.14 | 1.18 |
|  | Rhamnan | 0.33 | 0.25 | 0.19 | 0.18 |
|  | Klason Lignin | 13.64 | 13.92 | 12.23 | 9.96 |
|  | Acid Soluble Lignin | 5.31 | 5.00 | 3.99 | 2.41 |
|  | Extractives | 34.59 | 38.57 | 37.37 | 40.74 |

Standards were created using gene strands (Eurofins Genomics) of *E. coli K12* (bacteria), *Methanosarcina barkeri* (archaea), *Neocallimastix patriciarum* (fungi), and *Entodinium caudatum* (protozoa) which were amplified using the primers in Table 1S. PCR reactions contained 1x NH₄ reaction buffer, 1.5 μL 50 mM MgCl₂ solution, 1 μL 10 mM of each primer, 1 μL 100 mM dNTP mix, 0.4 μL BIOTAQ DNA polymerase, 37.1 μL water, and 2 μL template gene strands (20 – 40 ng) for a total reaction volume of 50 μL (BIOTAQ™ PCR Kit). For the fungi assay, MgCl₂ was increased to 2.5 uL of 50 mM solution and water altered accordingly. Cycle conditions were an initial denaturation 94°C for 2 min, and 30 cycles of 94 °C for 30 s, 60 °C for 15 s and 68 °C for 1 min (as in Denman, 2007 and Denman and McSweeny), except for protozoa where annealing was at 55°C and extension at 72°C and 2 min for each cycle (Sylverster et al., 2005). PCR products were purified using the Zymo DNA Clean & Concentrator-TM5 kit and used to prepare the calibration curves through serial dilutions from 10⁻² to 10⁻¹¹ ng μL^-1^.

Each qPCR contained 10 μL of Takyon™ N0 Rox SYBR® MasterMix dTTP Blue (Eurogentec), 2 μL of each primer (10 mM), 4 μL of water, and 2 μL of sample or standard were used, for a total volume of 20 µL. A LightCycler 480 Instrument (Roche, Penzberg, Germany) was programmed for a hot start at 95°C for 3 minutes, followed by 40 cycles of 95°C for 15 seconds, 60°C for 1 minute, and 1 second for acquisition (75°C for protozoa and fungi and 80°C for bacteria and methanogens). The program for the melt curve was one cycle of 95°C for 5 seconds and 65°C for 1 min. The calibration curve of each group was used to estimate the gene copy numbers per mL of sample.

### 2.7. Statistical analysis

Statistical analysis was conducted using R (R Core Team, 2021; V4.5.1). The effect of the treatments in Experiment 1 and 3 with repeated measures was analyzed using linear mixed effect (LME) and restricted maximum likelihood (REML) with the NLME package [26]. The random effect was the fermenter vessel, and the explanatory variables were the treatment and day of sampling. Transformation with the Box-Cox function was applied to the variables with no normal distribution via the MASS package [27]. An ANOVA test was performed in the models; in case of a significant difference (*p* ≤ 0.05), the Tukey’s Honest Significant Difference test was applied (*p* ≤ 0.05) using estimated marginal means (Lenth et al., 2023).

For experiment 2 and qPCR of the fermenters with non-repeated measured data, the homogeneity of variance was assessed using the Levene test (p ≥ 0.05), and the normal distribution of data was tested using the Shapiro-Wilk test (p ≥ 0.05). In cases where the assumptions were accepted, the ANOVA test was run (p ≤ 0.05), followed by Tukey’s Honest Significant Difference test (p ≤ 0.05). If the assumptions were not met, significance was tested using the Kruskal-Wallis test with the Dunn post-hoc test at p ≤ 0.05.

## 3. RESULTS AND DISCUSSION

### 3.1. Seasonal changes in grass characteristics

Samples of grass from different seasons, including grass silage as representative of winter feed for beef cattle in pasture-based systems, were analysed (Table 1). When comparing the elemental composition of the samples, a similar composition was observed in relation to carbon, hydrogen, sulphur and oxygen in all seasons; however, nitrogen was reduced from autumn until winter (from 4.08% to 2.73%). For the other elements, values were higher in the summer grass in comparison with other seasons for chromium, copper, manganese, molybdenum, nickel and zinc (between 1% and 5% for summer grass and 0.001% and 0.018% in other seasons). In grass from autumn and spring, and silage from winter, the elements in higher proportion were sodium (between 0.0% and 0.078%), iron (between 0.012% and 0.047%), and silicon (between 0.021% and 0.07%).

In the lignocellulosic composition (Table 1), a higher sugar content was observed in winter (44.88%), followed by summer (38.47%), autumn (36.09%), and finally spring (28.06%), with glucan (from 16.95% to 26.87%) and xylan (from 6.7% to 13.5%) as the most abundant sugars. In relation to total lignin (Klason and acid soluble), the content decreased from autumn to winter from 18.95% to 12.37%, showing the opposite trend to the total sugars. Extractives were between 34.59% and 40.74%, with the highest value in winter.

The observed changes in the grass composition over the seasons are a consequence of climate variability, soil fertility, management practices, and other factors (Hearn et al., 2023). The most important for the purpose of this research is that the variability over the year in the mineral composition, total sugars, lignin, and extractives in the grass potentially impacts the enteric methane emissions. Similar results were observed by Colas et al. (2022), with an increase in the cellulose content (spring: 17% OM -organic matter-, autumn: 26% OM), a decrease in the hemicellulose (spring: 23% OM, autumn: 34% OM), and no changes in the lignin (spring: 2.3% OM, autumn: 2.5% OM) during the comparison of Perennial Ryegrass from spring and summer of 2012. According to the authors, the autumn grass is collected after higher temperatures in summer, which increase the content of fibre (sugars + lignin).

### 3.2. Effect of the increase in the additive application in the rumen biological processes

The effect of increasing the frequency of application of ORAs CaO₂ and MgO₂ on the rumen biological processes of hydrolysis, fermentation and methanogenesis was evaluated using summer grass. The application of ORAs changed the ORP in relation to the control (Fig. 1S, Supporting Information), with a stronger impact using CaO₂ (Control: -336 mV, CaO₂ treated: +104 mV) and a lower impact with MgO₂ (Control: -275 mV, MgO₂ treated: -268 mV) when ORP was measured immediately after additive delivery. However, by 7, 14, and 21 days after additive delivery, the ORP was similar between control and CaO_2_ (*p* = 0.327), validating that the impact of CaO₂ on ORP is only for 6 h [11]. In cultures treated with MgO₂, ORP values more negative than the control was seen on days 7, 14, and 21 of culture, after additive delivery. Similar results were observed by Graham et al. (2025), where CaO₂ altered ORP values to +140 mV and MgO₂ to +50 mV using ex-situ probes, demonstrating different impacts of the ORAs on the ORP in the rumen cultures and potentially on the biological processes. In addition, the solubility of MgO₂ is low, acting as a slow-release additive [13], due to its O_2_ release rate is approximately 0.00157 h^-1^, longer than CaO_2_ with 0.25 h^-1^ [29].

The hydrolysis of lignin and cellulose/hemicellulose was determined by the solubilization of phenols and reducing sugars in the liquid phase of the cultures (Fig. 2). The phenols concentration was similar in control and CaO₂ treated cultures with 3, 6, and 9 doses (between 142 and 326 mg _Eq.Phenol_ L^-1^, *p* = 0.002) (Fig. 2a). However, when using MgO₂ less phenols were solubilised compared to the control (550 and 660 mg _Eq.Phenol_ L^-1^ respectively; Fig. 2b) on day 7. Phenols solubilization increased in cultures with 3 and 6 applications on day 21 (617-764 mg _Eq.Phenol_ L^-1^, *p* = 0.56), suggesting that MgO₂ reduced phenol solubilization, but once the additive was no longer applied, lignin hydrolysis recovered.

**Fig. 2:**
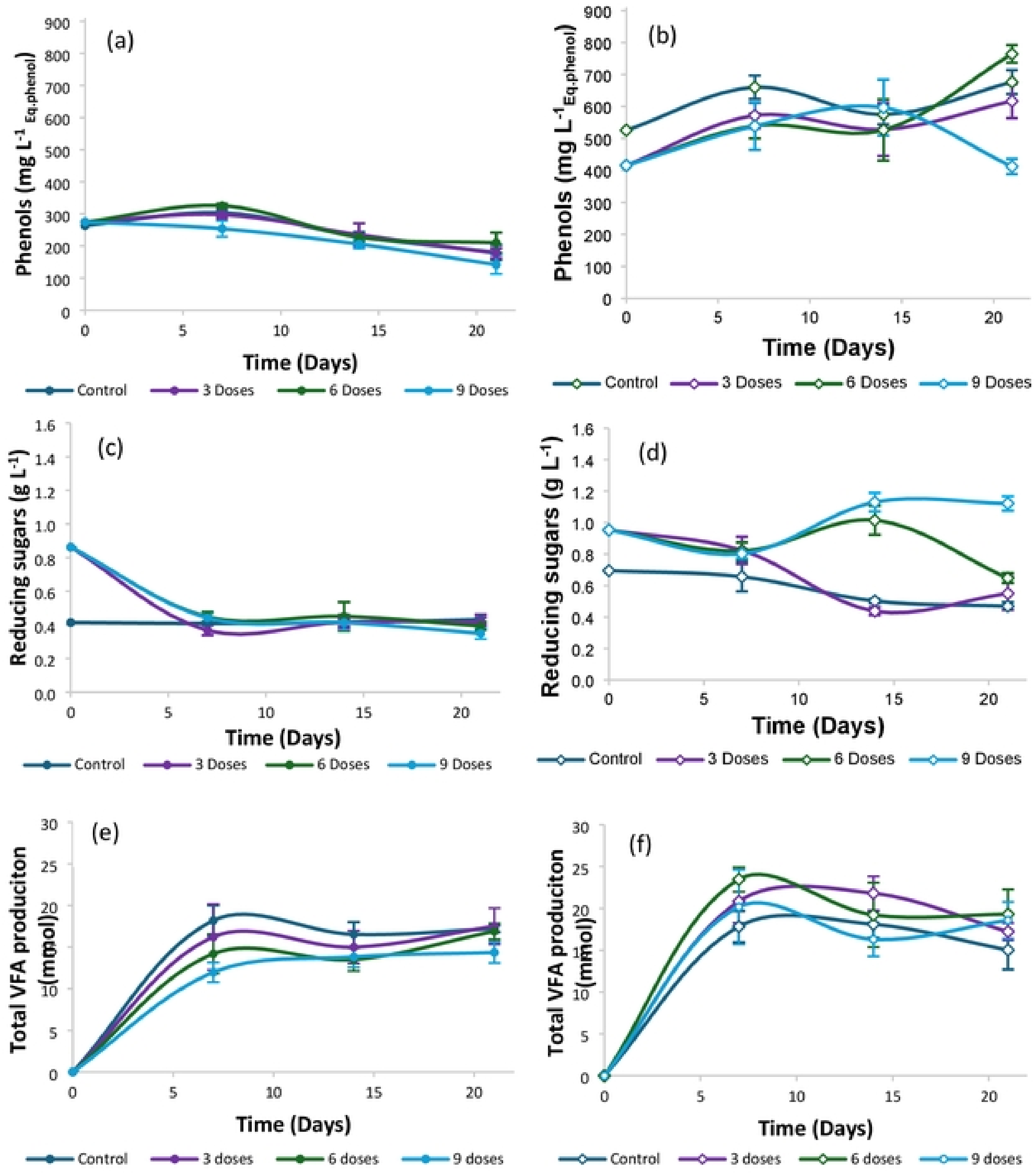
(a) Phenols using CaO_2_(b) Phenols using MgO_2_ (c) Reducing sugars using CaO_2_(d) Reducing sugars using MgO_2_.(e) Total VFA production using CaO_2_(f) Total VFA production using MgO_2_.

CaO₂ addition corresponded to an increase in the solubilization of reducing sugars (0.9 g L^-1^, Fig. 2c) in comparison to the control (0.4 mg L^-1^) on day 0 of the experiments and thereafter concentrations were similar to the control with 3, 6, and 9 applications (between 0.37 and 0.46 g L^-1^). Therefore, the addition of CaO₂ did not significantly affect cellulose and hemicellulose hydrolysis. Using MgO₂, a similar trend of an increase in the reducing sugars concentration in relation to the control was observed on day 0. In contrast to CaO_2_, this value remained higher until additive application stopped, and the values returned to those seen in the control. For example, in cultures receiving the lower 3 x MgO₂ doses, there were 0.95, 0.82, 0.44, and 0.55 g reducing sugars L^-1^ on days 0, 7, 14, and 21 of culture, showing that once the MgO₂ was no longer applied, reducing sugar solubilization decreased and was similar to the control (0.47 g L^-1^).

Analysing the initial hypothesis of this study, it was evidenced an impact of the ORAs in the hydrolysis of cellulose and hemicellulose, specifically due to the increase in the reducing sugars solubilization for both experiments with CaCO₂ (*p* = 0.273) and MgO₂ (*p* < 0.0001), being statistically significant with the last ORAs. Similar results were observed in other anaerobic ecosystems, such as the anaerobic digestion of synthetic wastewater, where the application of ORAs such as H₂O₂ increases the hydrolysis. The authors suggested that the O₂ provided for the H₂O₂ had less impact on the hydrolytic and acidogenic community because some bacteria of this group are facultative microorganisms that contain mechanisms to mitigate the oxidative stress caused by reactive oxygen species (Xu & He, 2021).

VFA production was used to evaluate the impact of the ORAs on fermentation (Fig. 2e and f). In experiments using CaO₂, control cultures produced higher total VFA concentrations (17.2 mmol in day 21) in comparison to the treated cultures (14.4 mmol g DOM^-1^ in day 21 for 9 doses) (Fig. 2e). However, when application of the additive stopped, VFA concentrations in the treated and control cultures reached similar values (*p* = 0.002). For example, in the experiments with 6 doses, VFA production was 14.2, 13.5, and 16.9 mmol on days 7, 14, and 21, respectively, showing an increase after day 14 when CaO₂ application stopped. Using MgO₂, total VFA production tended to be higher in treated cultures (for example, between 17.2 and 19.3 mmol on day 21) than in the control (for example, 15 mmol on day 21); however, no statistical significance was observed (*p* = 0.0458, Fig. 2f).

In terms of VFA profiles (Table 2), the CaO₂ treated and control cultures were similar, with the highest molar proportion being acetate (Control: 38.2%, Treated: from 35.7% to 42.9%), followed by butyrate (Control: 27.2%, Treated: from 24.7% to 26.8%) and propionate (Control: 23.7%, Treated: from 19.4% to 24.3%). While valerate and caproate appeared higher in CaO_2_ treated cultures, no dose-dependent relationship was seen in molar proportion of valerate (higher in 3 doses with 4.9% and lower in 6 doses with 3.8%) or caproate (higher in 3 doses with 6.1% and lower in 9 doses with 0.5%). The A:P ratio was higher with CaO₂ experiments (between 1.72 and 1.78) than the control (A:P ratio 1.61), however, it was not statistically different (*p* = 0.078).

**Table 2:**
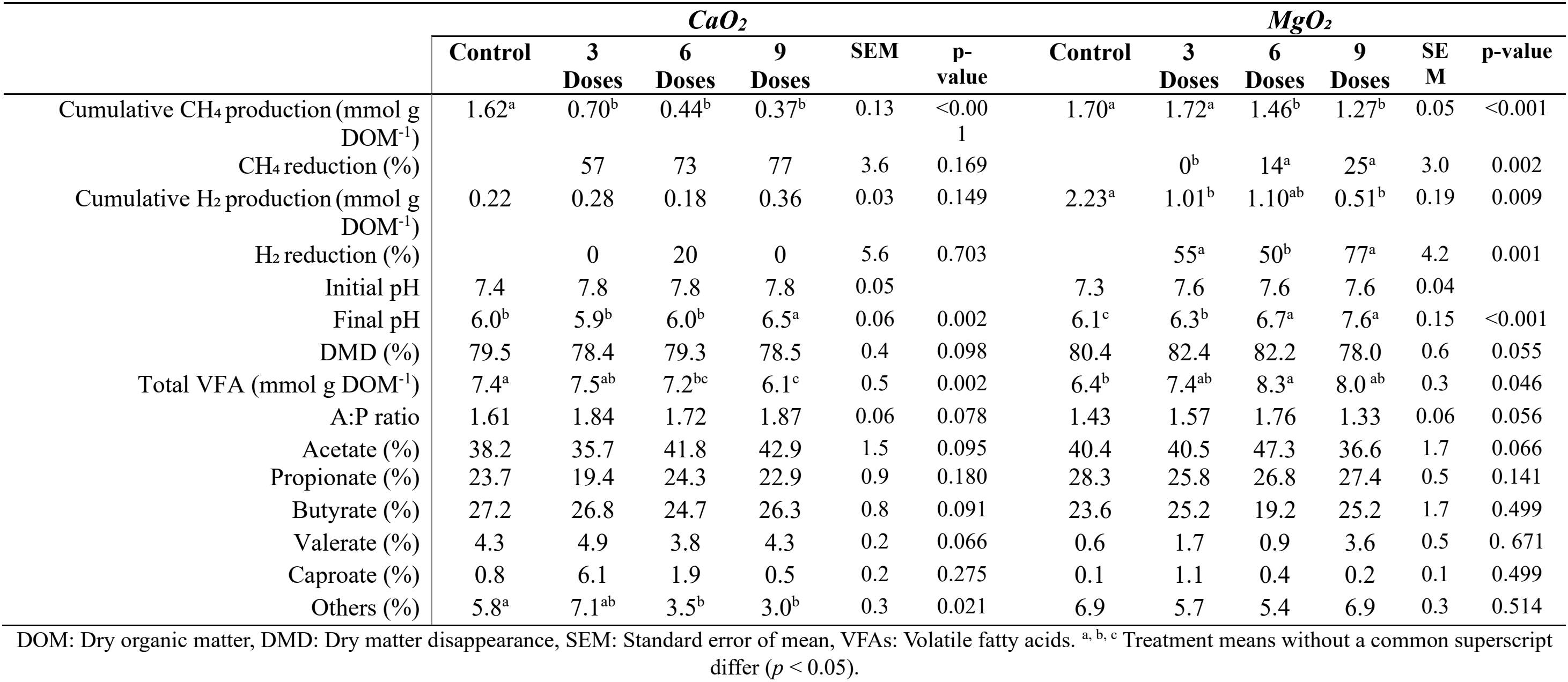
Fermentation and methanogenesis parameters increasing the application of CaO_2_ or MgO₂ (day 21).

VFAs profiles in experiments with MgO₂ showed a higher molar proportion of acetate (from 36.6% to 47.3%), followed by propionate (from 25.8% to 28.3%) and butyrate (from 19.2% to 25.2%) in control and additive treated cultures (Table 2 and Fig. 2S, Supporting Information, *p* > 0.05). Caproate and valerate molar proportions were higher in cultures receiving MgO₂ application (Caproate: 0.2-1.1% and Valerate: 0.9-3.6%) in comparison to the control (Caproate: 0.1% and valerate: 0.6%). Similarly, The A:P ratio was higher in cultures with 9 doses and lower in those with 6 doses, however, statistical significance was not observed (*p* > 0.05).

ORAs affected fermentation, enhancing the total VFA production in the case of MgO₂. The improvement in the hydrolysis of cellulose and hemicellulose during MgO₂ dosage probably increases the VFA production observed in the treated cultures (Control: 6.4 mmol g DOM^-1^ and 9 doses MgO2: 8 mmol g DOM^-1^). Similar VFA results were observed in other studies using CaO₂ using beef cattle in vivo (Control: 118.9 mmol and 2.25% CaO₂: 93.9 mmol) [12] and in vitro (Control 48 mmol d^-1^ and CaO₂ 35 mmol d^-1^) [11].

Most in vivo studies using feed additives for CH_4_ mitigation (chemicals, essential oils, microalgae, plant extracts, direct-fed microbials, and others) showed a reduction in the A:P ratio, with an increase in propionate concentrations (Martins et al., 2024). However, in most of the experiments with CaO₂ and MgO₂ in this study, an increase in the A:P ratio was observed, perhaps due to the redirection of electrons to long-chain fatty acids such as caproate and valerate, referenced as hydrogen sinks in conditions of methanogenic restrictions [31].

When evaluating the effect of increasing CaO₂ application rate on methanogenesis (Fig. 3 and Table 2), first total fermentative biogas production was investigated and was higher in the control (523 mL) than in the treated cultures (from 447 to 476 mL, *p* < 0.0001) (Fig 3a). For MgO₂ experiments (Fig 3b), the cumulative biogas production was lower in treated cultures (between 409 and 536 mL on day 21) than in the control (548 mL on day 21); however, when the additive was no longer applied, the cumulative biogas production of the control and MgO₂ experiments was similar (*p* < 0.0001). For example, in the culture with 3 doses of MgO₂, the cumulative biogas production was 199 mL on day 7 (vs 228 mL in control) and 376 mL on day 14 (vs 393 mL in control) when no more MgO₂ was applied.

**Fig. 3:**
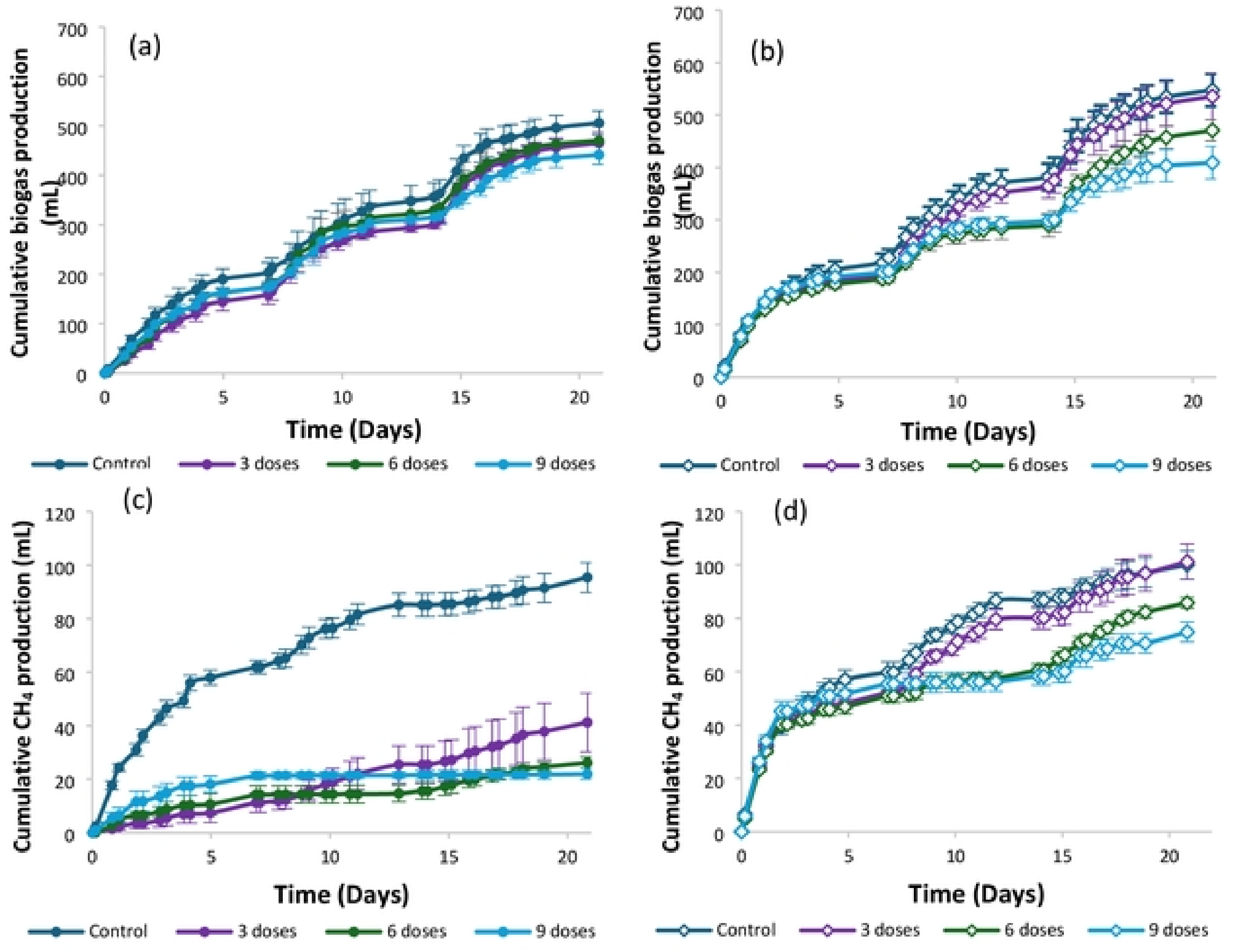
(a) Cumulative biogas using CaO_2_(b) Cumulative biogas using MgO_2_ (c) Cumulative CH_4_ using CaO_2_ (d) Cumulative CH_4_ using MgO_2_.

The application of CaO₂ reduced cumulative CH₄ production (Fig. 3c and Table 2) in all treated cultures between 57% and 77% (*p* < 0.001), maintaining the mitigative effect for the 21 days of the experiment, even after additive was no longer applied (Control: 1.4 mmol CH₄ g DOM^-1^ and CaO₂ treated: 0.4 and 0.7 mmol CH₄ g DOM^-1^). In experiments with MgO₂, cumulative CH₄ production showed the same behaviour as the biogas, with lower production during days that the MgO₂ was applied and recovery once the MgO₂ addition was suspended (Fig 3d, *p* < 0.001). For example, for cultures receiving 3 doses, cumulative CH_4_ was 52 and 80 mL on days 7 and 14, respectively, with day 14 being similar to the control (87 mL) due to the suspension in MgO₂ application.

In terms of cumulative H₂ (Table 2), 3 doses (0.28 mmol H₂ g DOM^-1^) and 9 doses of CaO₂ (0.36 mmol H₂ g DOM^-1^) did not show appear to cause a reduction, with production similar to the control (0.22 mmol H₂ g DOM^-1^, *p* = 0.149). Conversely, MgO₂ application significantly impacted cumulative H₂, with reductions of 55%, 50%, and 77% seen with 3, 6 and 9 doses (*p* = 0.001). A reduction in cumulative H₂ was observed in Roskam et al. (2024) from 0.59 g d^-1^ in controls and 0.38 g d^-1^ in beef cattle fed with 2.25% CaO₂, potentially due to protozoal defaunation or an increase in microbial biomass. However, these alternatives could not be verified in this section of our work; the cause of the H₂ reduction will be investigated in experiment 3.

Another important fermentation parameter is pH (Table 2), where an increase in pH was seen in cultures receiving both CaO₂ (pH 7.8) and MgO₂ addition (pH 7.6) compared to the control (pH 7.3-7.4) at the beginning of the culture. These values returned to those seen in the control once additive application stopped in the case of CaO₂ (average pH 6.1) and higher for MgO₂ (average pH 6.9). The pH increase in experiments with ORAs is explained by the basic nature of the additives themselves, as well the production of basic compounds as part of their decomposition such as Mg(OH)₂ from MgO₂ or Ca(OH)₂ with buffer capacity.

The impact of the ORAs on digestibility was evaluated using the DMD (Table 2), where similar DMD was seen in control and CaO_2_ treated cultures (control: 79.5% and CaO₂ treated: 78.4-79.3%, *p* = 0.098) and MgO₂ treated cultures (control: 80.4% and MgO₂ treated: 78.0-82.4%, *p* = 0.055). These indicate that for CaO₂ and MgO₂ there was no negative impact on forage digestibility, which is an important indicator of the safety of these products, with a selective function to impact the methanogenesis at the same time that the nutrient degradation efficiency was unchanged. However, these results should be considered with caution because more studies are necessary to confirm the impact of these additives on digestibility.

Our initial hypothesis was that the biological processes of hydrolysis and acidogenesis would not be affected by increasing the ORAs despite a reduction in methanogenesis. However, the ORAs impacted the hydrolysis of cellulose and hemicellulose; specifically, an increase in the solubilization of reducing sugars was seen for MgO₂ and phenols with CaO₂. In addition, it significantly impacted the fermentation, with a decrease in total VFA production after 9 doses of CaO₂ and an increase with 6 doses of MgO₂. Similar results were observed in other anaerobic ecosystems, such as the anaerobic digestion of synthetic wastewater, where the application of ORAs such as H₂O₂ increases hydrolysis [30]. The authors suggested that the O₂ provided by the H₂O₂ had less impact on the hydrolytic and acidogenic community because some bacteria of this group are facultative microorganisms that contain mechanisms to mitigate the oxidative stress caused by reactive oxygen species [30].

In relation to CH_4_ mitigation, the of ORAs used here significantly reduced methanogenesis and further supports findings demonstrated in-vivo and in-vitro (Graham et al., 2025; Roskam et al., 2024). However, this was the first time investigating these additives using only grass as a substrate to provide information more relevant to pasture-based systems. This work verified that for CH₄ mitigation with CaO₂, fewer applications are necessary because the mitigative effect remains after additive is no longer administered. Therefore, the strategies for CH_4_ mitigation using ORAs should be optimized for different feeds because while the mode of action can be similar, the effect on microbial process in the rumen may differ. At the same time, propose alternative uses of the ORAs: promotion of hydrolysis and fermentation with MgO₂ and longer-term CH_4_ mitigation with CaO₂. In both cases, the increase in application of ORAs did not negatively affect other important rumen biological processes, with equivalent efficiency of feed utilization and no CH_4_ inhibition failure after repeated applications, and restoration of hydrolytic and fermentative functions after the interruption of additive application.

### 3.3. Methane mitigation using grass from different seasons

As higher CH₄ mitigation was observed using CaO₂, this ORAs was selected for the next phase of research, where it’s mitigative effects were evaluated in the presences of grass/silage from different seasons as a substrate. CaO₂ supplementation increased the ORP with grass from all the seasons (Fig. 4), with similar positive values at the beginning of the experiments (between +61.7 and +121.6 mV), reduction to negative values between 6-10 h after application and values close to the controls after 48 h of experiment (average for controls = -326.2 mV and CaO₂ treated: -351.8 mV).

**Fig. 4:**
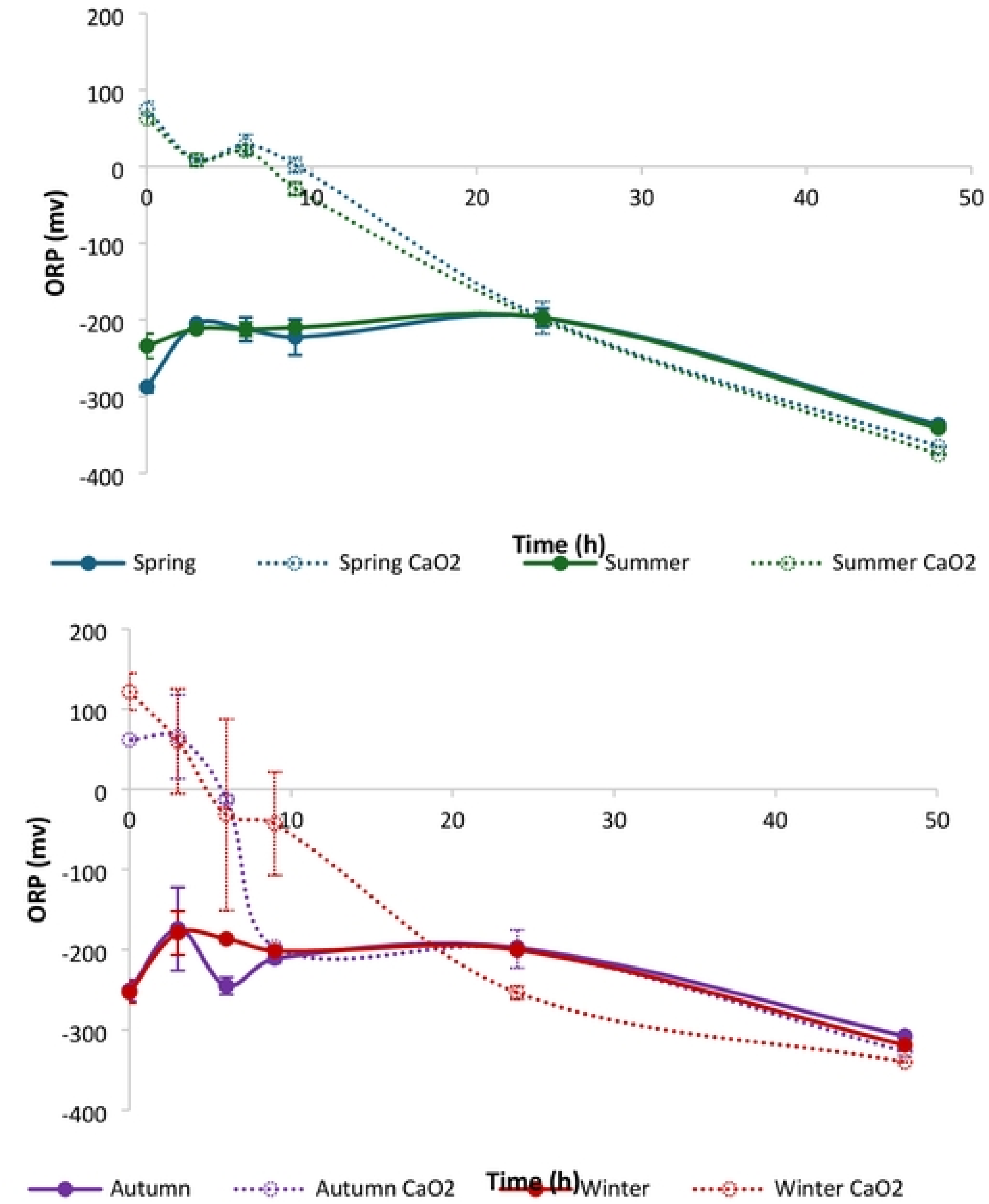
Oxidation-Reduction Potential (ORP) during batch cultures using grass and silage from different seasons and CaO_2_.

Biogas production (Fig. 5) varied as a function of grass substrate, with higher cumulative biogas production from summer grass (337 mL) and lower production from spring grass (185 mL) in the control vessels. When CaO₂ was added to the cultures, the cumulative biogas was reduced for grass from all the seasons, with higher reductions in winter (62%), followed by summer (49%), autumn (40%) and spring (18%) grasses. Therefore, changes in the grass characteristics impacted both the production of biogas and the extent to which it was reduces upon CaO_2_ application.

**Fig. 5:**
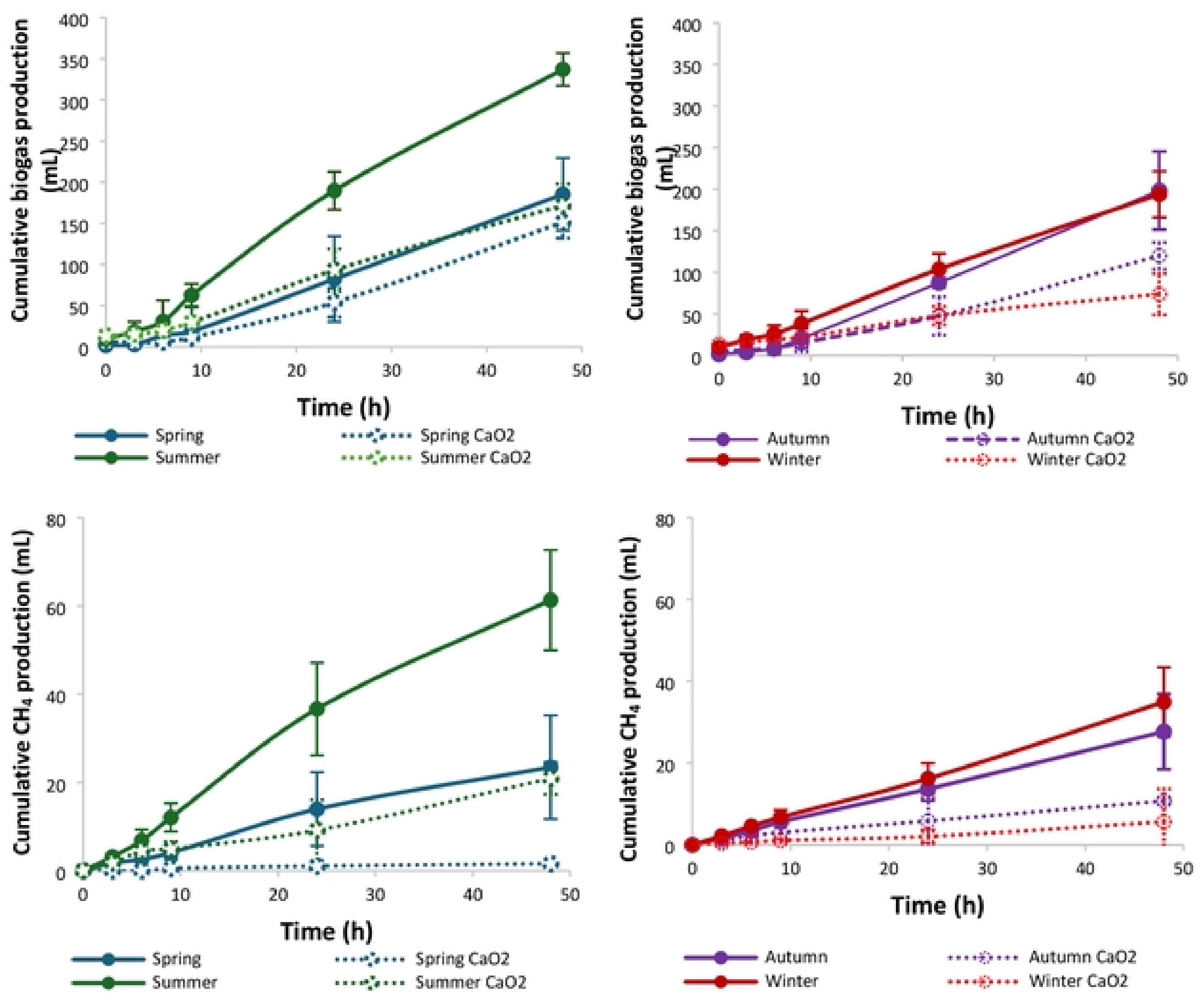
Cumulative biogas and CH_4_ using grass and silage from different seasons and CaO_2_.

Cumulative CH₄ production was higher in control cultures (between 23.5 and 61.3 mL or 0.41 and 1.04 mmol CH₄ g DOM^-1^) (Fig. 5 and Table 3) than cultures treated with CaO₂ (between 1.6 and 20.9 mL or 0.03 and 0.36 mmol CH₄ g DOM^-1^, *p* <0.001). The grass from summer produced more cumulative CH₄ (61.3 mL) and from spring, less (23.5 mL). However, the CH₄ mitigation was not proportional in the different seasons (*p* < 0.001), with higher mitigations in spring (93%), followed by winter (84%), summer (66%) and finally autumn (61%). Higher cumulative biogas and CH₄ production using summer grass is positively corelated to the higher concentration of total minerals (*p* ≤ 0.05, Fig. 3S, Supporting Information).

**Table 3:** Fermentation parameters using grass and silage from different seasons and CaO_2._

|  | ***Spring*** | ***Spring CaO<sub>2</sub>*** | ***Summer*** | ***Summer CaO<sub>2</sub>*** | ***Autumn*** | ***Autumn CaO<sub>2</sub>*** | ***Winter*** | ***Winter CaO<sub>2</sub>*** | ***SEM*** | ***p-value*** |
|---|---|---|---|---|---|---|---|---|---|---|
| Cumulative CH<sub>4</sub> (mmol g DOM<sup>-1</sup>) | 0.41<sup>b</sup> | 0.03<sup>c</sup> | 1.04<sup>a</sup> | 0.36<sup>bc</sup> | 0.49<sup>bc</sup> | 0.19<sup>bc</sup> | 0.60<sup>ab</sup> | 0.10<sup>c</sup> | 0.07 | <0.001 |
| CH<sub>4</sub> reduction (%) |  | 93<sup>a</sup> |  | 66<sup>b</sup> |  | 61<sup>b</sup> |  | 84<sup>a</sup> | 4.6 | <0.001 |
| Initial pH | 7.57 | 7.79 | 7.23 | 7.25 | 7.38 | 7.77 | 7.45 | 7.71 |  |  |
| Final pH | 6.29<sup>ab</sup> | 6.45<sup>a</sup> | 6.34<sup>bcd</sup> | 6.66<sup>ab</sup> | 6.73<sup>d</sup> | 6.75<sup>cd</sup> | 6.51<sup>d</sup> | 6.70<sup>abc</sup> | 0.03 | <0.001 |
| DMD (%) | 57.6<sup>a</sup> | 50.7<sup>a</sup> | 22.4<sup>bc</sup> | 17.8<sup>cd</sup> | 34.0<sup>b</sup> | 50.9<sup>a</sup> | 6.5<sup>d</sup> | 32.9<sup>bc</sup> | 3.2 | <0.001 |
| Total VFA (mmol gDOM<sup>-1</sup>) | 4.81 | 3.93 | 7.22 | 5.23 | 6.07 | 4.85 | 7.39 | 7.15 | 0.34 | 0.161 |
| A:P ratio | 3.15<sup>abc</sup> | 2.35<sup>bc</sup> | 3.66<sup>a</sup> | 1.94<sup>c</sup> | 3.27<sup>ab</sup> | 2.58<sup>abc</sup> | 2.21<sup>bc</sup> | 2.38<sup>bc</sup> | 0.12 | <0.001 |
| Acetate (%) | 69.0<sup>ab</sup> | 60.9<sup>ab</sup> | 71.1<sup>a</sup> | 60.0<sup>b</sup> | 69.2<sup>ab</sup> | 66.0<sup>ab</sup> | 59.1<sup>b</sup> | 58.9<sup>b</sup> | 1.1 | <0.001 |
| Propionate (%) | 21.9<sup>ab</sup> | 25.9<sup>ab</sup> | 19.4<sup>b</sup> | 30.9<sup>b</sup> | 21.2<sup>b</sup> | 25.6<sup>ab</sup> | 26.7<sup>ab</sup> | 24.8<sup>ab</sup> | 0.8 | <0.001 |
| Butyrate (%) | 7.1<sup>c</sup> | 12.0<sup>ab</sup> | 6.6<sup>c</sup> | 6.4<sup>c</sup> | 6.9<sup>c</sup> | 5.9<sup>c</sup> | 9.8<sup>b</sup> | 11.8<sup>ab</sup> | 0.5 | <0.001 |
| Valerate (%) | 0.9<sup>c</sup> | 0.0<sup>c</sup> | 1.0<sup>b</sup> | 0.5<sup>b</sup> | 1.1<sup>b</sup> | 0.8<sup>b</sup> | 1.6<sup>a</sup> | 2.4<sup>a</sup> | 0.1 | <0.001 |
| Caproate (%) | 0.0<sup>b</sup> | 0.0<sup>b</sup> | 0.0<sup>ab</sup> | 0.0<sup>b</sup> | 0.3<sup>ab</sup> | 0.1<sup>ab</sup> | 0.4<sup>a</sup> | 0.2<sup>a</sup> | 0.03 | <0.001 |
| Others (%) | 1.2 | 1.2 | 1.8 | 2.2 | 1.3 | 1.6 | 2.3 | 1.8 | 0.1 | 0.075 |

DOM: Dry organic matter, DMD: Dry matter disappearance, SEM: Standard error of mean, VFAs: Volatile fatty acids. <sup>a, b, c</sup> Treatment means without a common superscript differ (p< 0.05).

A positive correlation between methane reduction and the concentration of extractives and a negative one with the ADF (Acid Detergent Fiber: glucan + klason + acid-soluble lignin, p ≤ 0.05, Fig. 4S). Extractives (the soluble, non-structural fraction of the grass) represent components easily available. On the contrary, the more fibre (ADF) reduces the nutrient intake due to the recalcitrance of the lignin. In both cases, the correlation with the methane reduction is not a consequence of a better activity of the CaO₂, but more of the diet digestibility that promotes more or less methane production [32,33]. Therefore, the presented results could be considered to identify opportunities for improvement in the ORAs design and application, considering modifications in the dose or frequency of application to allow more consistent results over the year.

When these results are compared with the literature, it is interesting to notice how the CH₄ emissions are related to the local specific environmental conditions that affect the quality of the grazing systems. For example, Nunes et al. (2023) saw that bovines in the Azores archipelago (Portugal) fed with summer grass emitted more CH₄ (20.01 kg CH₄) than those fed with autumn grass (15.55 kg CH₄). They proposed that the higher quality of the autumn grass in terms of nutrient content reduced CH₄ emissions. In contrast, higher digestibility of summer grass raises CH₄ emissions [34]. In the case of our study, summer grass originating from Ireland had a low nitrogen and sulphur content but a higher content of other elements, which increased the CH₄ emissions in comparison to grasses from the rest of the year, demonstrating that environmental and climate characteristics should be considered when CH₄ mitigation strategies are designed.

The pH for the cultures with CaO₂ applications showed higher pH (between 7.25 and 7.79) than the controls (between 7.23 and 7.57) at the beginning of the experiment; however, after 48 h of incubation, the pH decreased in all the treatments (between 6.29 and 6.75). This pH reduction is likely due to VFA accumulation in the cultures, as no continuous addition of buffer occurred in this batch system.

The effect of CaO₂ on digestibility was evaluated by measuring the DMD (Table 3). In control cultures, higher DMD was observed with spring grass (58%) and lower with winter silage (6.5%). In cultures with CaO₂ application, a numerical reduction in DMD was observed in all the seasons (*p* < 0.001). An increase in digestibility using CaO₂ was expected due to the improvement in hydrolysis (as solubilization of phenols) seen in 3.2 section; however, this was not observed in grass from all seasons. Grass digestibility was likely related to the lignocellulosic characteristics; for example, higher DMD was observed in spring grass with the lower content of total sugars and lignin (47%), opposite to winter silage (total sugars and lignin: 57%), with significant negative correlation (*p* ≤ 0.05, Fig. 3S, Supporting Information). Cellulose, hemicellulose, and lignin are organized in a complex and rigid structure in grasses [35], and this reduces access of hydrolytic enzymes for transformation fermentation products and finally CH₄, explaining why in grass with a higher composition of lignocellulose, the digestibility decreases.

Total VFA production (Table 3) was higher from winter grass (7.39 mmol g DOM^-1^) and lower from spring grass (4.81 mmol g DOM^-1^). Similar to the DMD, the total VFA production was positively correlated with content in hemicellulose components because are the substrate for the fermentation, and negative with the lignin due to is a component of difficult degradation (Fig. 3S, *p* ≤ 0.05) [35].

CaO₂ application reduced the total VFA production from all grass samples (average controls: 6.37 mmol g DOM^-1^ and average CaO₂ treated: 5.29 mmol g DOM^-1^), however, no statistical difference was observed. The A:P ratio was significantly reduced in the cultures with CaO₂ addition that were fed spring or summer grass (between 1.94 and 2.35, *p* <0.001) in comparison with the controls (between 3.15 and 3.66) due to an increase in the molar proportion of propionate with a reduction in acetate. The reduction in the A:P ratio is commonly reported in studies using feed additives for the reduction of methanogenesis, such as MgO₂, urea hydrogen peroxide [13], seaweed [6], nitroglycerin, nitrophenol [36], and others. This is due to propionate production consuming two H₂ molecules, alleviating the pressure of H_2_ accumulation and allowing the synthesis of a VFA that can be an energy source for the host and increase animal productivity [37].

The molar proportion of valerate was higher in controls (between 0.87% and 1.15%) than in CaO₂-treated cultures (between 0 and 0.84%), except for winter grass-fed cultures (*p* > 0.05). In the cultures fed silage, an increase in valerate was seen (from 1.61% to 2.43%) when CaO₂ was applied, perhaps demonstrating that the higher CH₄ mitigation observed was concurrent with the use of valerate as a H_2_ sink. Caproate production showed a relation with the grass characteristics, with higher values for the control cultures with autumn and winter grass (*p* <0.001). An increase in valerate and caproate, as a means of incorporating metabolic hydrogen, is considered common in experiments with methanogenesis reductions (Ungerfeld, 2015). In the case of CaO₂ additives, the predominant production of valerate over caproate was recurrent (section 2.3). Perhaps, the accumulation of propionate in the cultures with CaO₂ enabled the reverse beta oxidation pathway, where propionate (with 3 C molecules) is elongated to valerate (with 5 C molecules) [38].

As we hypothesised, CH₄ mitigation using ORAs was affected by changes in the grass characteristics during different seasons. This was a consequence of changes in the lignocellulosic structure of the grass that affected the access of the microorganisms to the fermentable material, impacting biogas, CH₄, and VFA production at the same time as digestibility. However, we validated that CaO₂ was effective at mitigating CH₄ from grass grown in all four seasons, with no negative impact on the digestibility. This opens opportunities to optimize design and delivery of ORAs to take into consideration variables that impact the quality of the grass, including but not limited to environmental and soil characteristics, fertilizer addition, age and species of the plants.

### 3.4. Methane mitigation and changes in the carbon and hydrogen balance

In DFCC fermenters, ORP was measured immediately after CaO₂ and grass were added to the fermenters during the adaptation period (Fig. 5S, Supporting Information), and values of between +103 and +173 mV were seen for the CaO₂-treated vessels in contrast to ORPs between -229 and -327 mV for the control cultures. Over the course of this period the average ORP was -302 mV (± 35) in controls versus -135 mV (± 57) in CaO₂ treated vessels. These results demonstrated that even when CaO₂ was not added every day, the effect of the additive on ORP remained and indeed ORP values higher than -300 mV, reported as needing to inhibit the methanogenesis [39], were consistently seen. This is the reason why the potential reduction of application from daily to 3 times per week or potentially less could be a strategy to mitigate CH₄ in a stable way with a cost and operational reduction.

Daily biogas production (Fig. 6) was higher for the cultures with CaO₂ addition (3593 ± 380 mL d^-1^) in comparison with the controls (3132 ± 276 mL d^-1^). Daily CH₄ production showed the opposite trend, with significantly higher production from control (118 mL d^-1^ or 0.65 mmol g DOM^-1^ d^-1^; *p* = 0.023) and lower for CaO₂ cultures (31 mL d^-1^ or 0.17 mmol g DOM^-1^ d^-1^, Fig. 6 and Table 4). These contrast with biogas production using batch (section 3.3) and semi-continuous (section 3.2) experiments, demonstrating that changes in the operation mode of the cultures affect biogas and CH₄ production. These results can be explained by the thermodynamic differences between operation modes, where in the batch experiments the accumulation of biogas increased the H₂ partial pressure inside the system, promoting propionate production [31]. On the contrary, the continuous systems better simulate the rumen as they operate close atmospheric pressure [31], probably allowing more gaseous than liquid products in experiment 3.

**Fig. 6:**
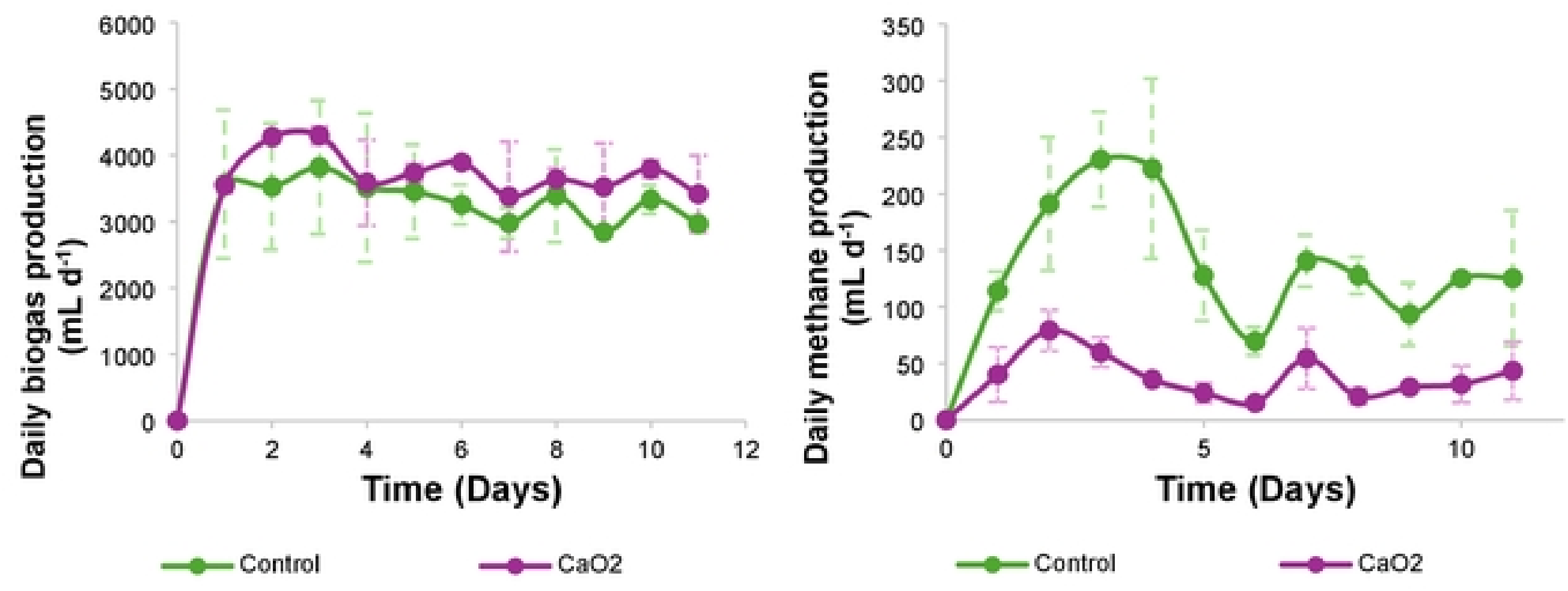
Daily biogas and CH_4_ in dual-flow continuous culture fermenters (DFCC).

**Table 4:**
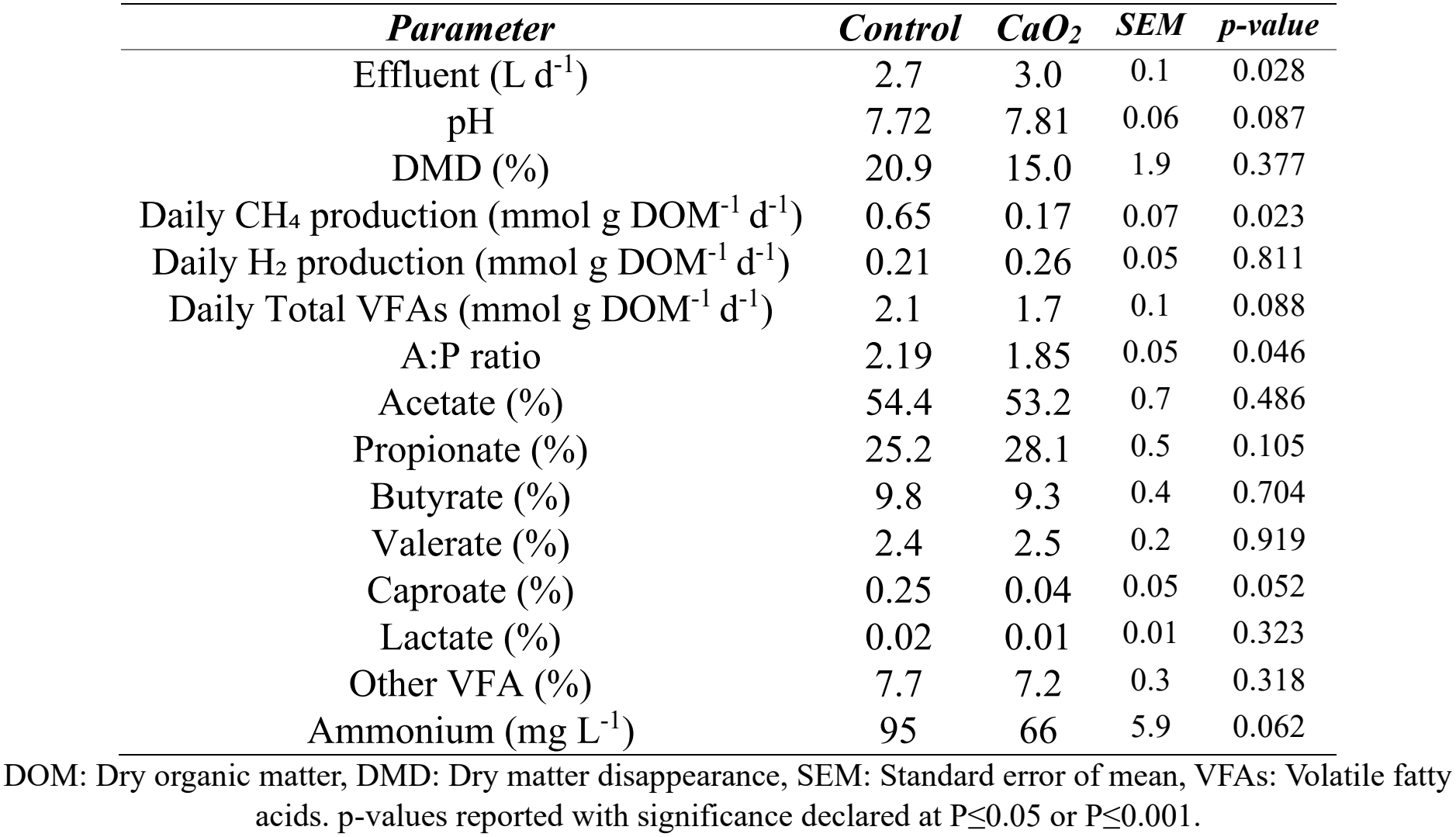
Fermentation parameters in the dual-flow continuous culture fermenters.

| ***Parameter*** | ***Control*** | ***CaO<sub>2</sub>*** | ***SEM*** | ***p-value*** |
|---|---|---|---|---|
| Effluent (L d<sup>-1</sup>) | 2.7 | 3.0 | 0.1 | 0.028 |
| pH | 7.72 | 7.81 | 0.06 | 0.087 |
| DMD (%) | 20.9 | 15.0 | 1.9 | 0.377 |
| Daily CH<sub>4</sub> production (mmol g DOM<sup>-1</sup> d<sup>-1</sup>) | 0.65 | 0.17 | 0.07 | 0.023 |
| Daily H<sub>2</sub> production (mmol g DOM<sup>-1</sup> d<sup>-1</sup>) | 0.21 | 0.26 | 0.05 | 0.811 |
| Daily Total VFAs (mmol g DOM<sup>-1</sup> d<sup>-1</sup>) | 2.1 | 1.7 | 0.1 | 0.088 |
| A:P ratio | 2.19 | 1.85 | 0.05 | 0.046 |
| Acetate (%) | 54.4 | 53.2 | 0.7 | 0.486 |
| Propionate (%) | 25.2 | 28.1 | 0.5 | 0.105 |
| Butyrate (%) | 9.8 | 9.3 | 0.4 | 0.704 |
| Valerate (%) | 2.4 | 2.5 | 0.2 | 0.919 |
| Caproate (%) | 0.25 | 0.04 | 0.05 | 0.052 |
| Lactate (%) | 0.02 | 0.01 | 0.01 | 0.323 |
| Other VFA (%) | 7.7 | 7.2 | 0.3 | 0.318 |
| Ammonium (mg L<sup>-1</sup>) | 95 | 66 | 5.9 | 0.062 |

DOM: Dry organic matter, DMD: Dry matter disappearance, SEM: Standard error of mean, VFAs: Volatile fatty acids. p-values reported with significance declared at P≤0.05 or P≤0.001.

In the DFCCs with CaO₂ addition, a slightly increase in the daily H₂ production was observed (0.26 mmol g DOM^-1^ d^-1^ in comparison with 0.21 mmol g DOM^-1^ d^-1^ in the control, Table 4, *p* = 0.811). Possibly, the increase in the daily biogas production observed in the CaO_2_ fermenters was partially explained by the increase in the H₂ synthesis. Perhaps the operation of the continuous cultures under unpressurized conditions promoted an increase in H₂ production. These results are similar to the study of Ungerfeld (2015) during a meta-analysis of different strategies for CH₄ mitigation, who noted a reduction in the CH_4_ production in both batch and continuous systems because between 6 and 10% of the metabolic hydrogen was used for the synthesis of gas H₂.

The pH of the effluents was higher in the CaO₂ cultures (pH 7.81) than in the controls (pH 7.72), similar to the results of experiments 1 and 2. Digestibility was evaluated by comparing the DM going in and out of the fermenters during sampling days, where a slight reduction in the DMD was observed in cultures with CaO₂ (15%) versus control (20.9%) which was not statistically different (*p* = 0.377).

Daily VFA production was similar between control and CaO₂-treated cultures (2.1 and 1.7 mmol g DOM*^-^*^1^ d^-1^, respectively; *p* = 0.088). The same tendency was observed for lactate, acetate, butyrate and valerate molar proportions (*p* ≥ 0.05). The values for ethanol were lower than the detection limit in all the fermenters and effluent samples. However, CaO₂ significantly reduced the A:P ratio (*p* = 0.046), as observed in experiment 2. In contrast, the molar proportion of propionate increased in the CaO₂-treated cultures, suggesting again a process of synthesis of propionate as electron sink.

Ammonium (NH₄⁺) was quantified in significantly higher concentrations in the control effluents (95 mg L^-1^) than in the CaO₂-treated (66 mg L^-1^, *p* = 0.062), which could either indicate that the ORAs reduced the breakdown of proteins or increased the synthesis of bacterial cells because it was used for the synthesis of amino acids [35].

The metabolic hydrogen and carbon balance were calculated, taking into consideration the liquid and gaseous products obtained during operation of the DFCC [18,40] (Table 5). A higher consumption of [2H] for the synthesis of hydrogen (*p* = 0.56) in conjunction with a lower synthesis of CH₄ (*p* = 0.029) was observed in treated bottles. The same was observed for the carbon balance, with lower C destined for the production of CH₄ in CaO₂-treated fermenters in comparison to the control (*p* = 0.029). These results confirm the hypothesis that ORAs change the carbon and hydrogen balance in in-vitro rumen ecosystems. As explained by Ungerfeld & Newbold (2018), CH_4_ mitigation redirects the hydrogen and carbon electrons towards synthesis of fermentative products such as VFAs instead of CH_4_, however, no statistically significant change in the synthesis of VFA was observed (*p* ≥ 0.05) during the application of CaO₂.

**Table 5:**
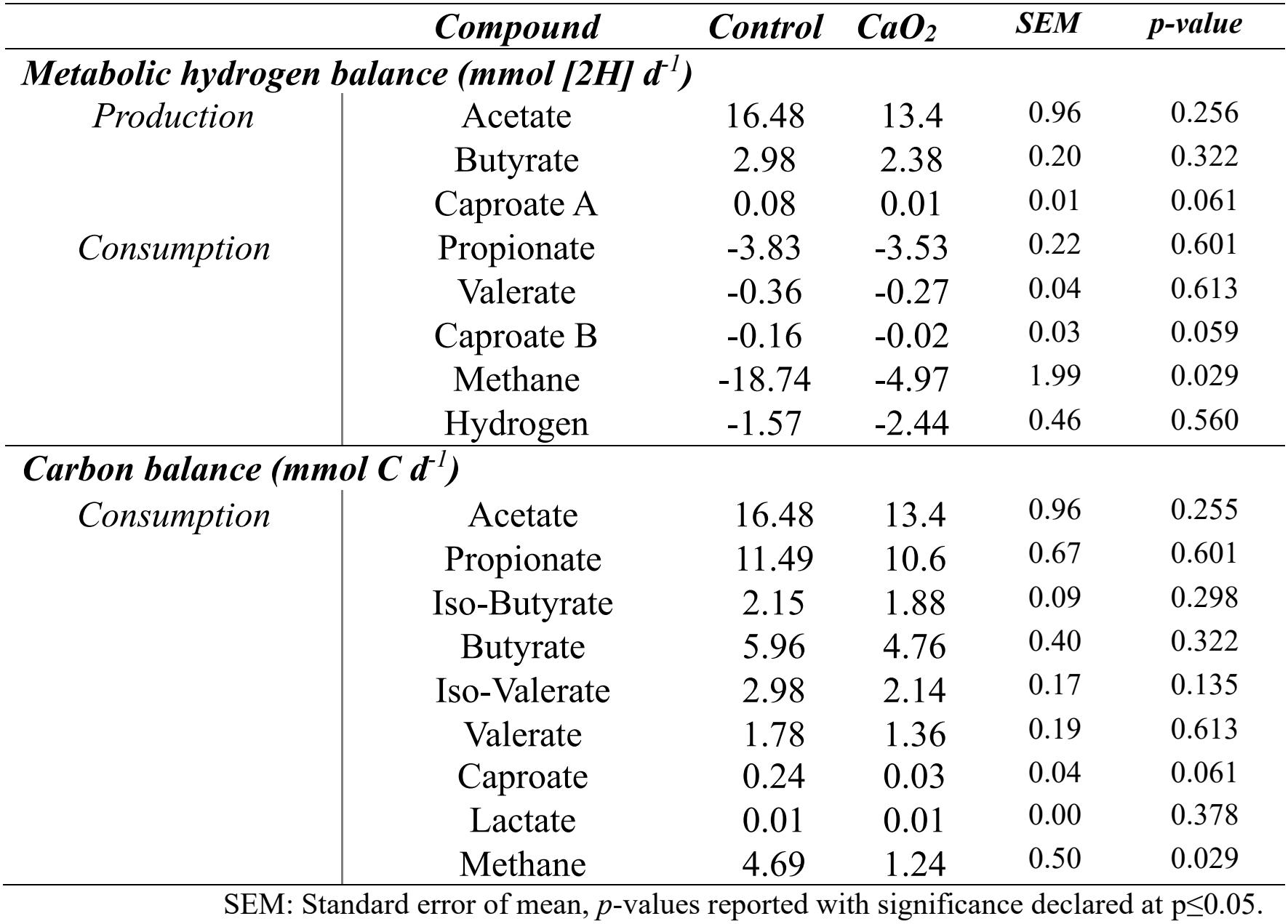
Metabolic hydrogen and carbon balance in the dual-flow continuous culture fermenters (DFCC).

|  | ***Compound*** | ***Control*** | ***CaO<sub>2</sub>*** | ***SEM*** | ***p-value*** |
|---|---|---|---|---|---|
| ***Metabolic hydrogen balance (mmol [2H] d<sup>-1</sup>)*** |  |  |  |  |  |
| *Production* | Acetate | 16.48 | 13.4 | 0.96 | 0.256 |
|  | Butyrate | 2.98 | 2.38 | 0.20 | 0.322 |
|  | Caproate A | 0.08 | 0.01 | 0.01 | 0.061 |
| *Consumption* | Propionate | -3.83 | -3.53 | 0.22 | 0.601 |
|  | Valerate | -0.36 | -0.27 | 0.04 | 0.613 |
|  | Caproate B | -0.16 | -0.02 | 0.03 | 0.059 |
|  | Methane | -18.74 | -4.97 | 1.99 | 0.029 |
|  | Hydrogen | -1.57 | -2.44 | 0.46 | 0.560 |
| ***Carbon balance (mmol C d<sup>-1</sup>)*** |  |  |  |  |  |
| *Consumption* | Acetate | 16.48 | 13.4 | 0.96 | 0.255 |
|  | Propionate | 11.49 | 10.6 | 0.67 | 0.601 |
|  | Iso-Butyrate | 2.15 | 1.88 | 0.09 | 0.298 |
|  | Butyrate | 5.96 | 4.76 | 0.40 | 0.322 |
|  | Iso-Valerate | 2.98 | 2.14 | 0.17 | 0.135 |
|  | Valerate | 1.78 | 1.36 | 0.19 | 0.613 |
|  | Caproate | 0.24 | 0.03 | 0.04 | 0.061 |
|  | Lactate | 0.01 | 0.01 | 0.00 | 0.378 |
|  | Methane | 4.69 | 1.24 | 0.50 | 0.029 |

SEM: Standard error of mean, *p*-values reported with significance declared at p≤0.05.

### 3.5. Methane mitigation and changes in the microbial community

Quantification of genes representing the community of archaea, bacteria, protozoa, and fungi was performed in the fermenters (Fig. 7) and effluents (Fig. 6S, Supporting Information) Archaea quantification, specifically for the *mcrA* gene characteristic of methanogenic archaea (Fig. 7a), showed a numeric reduction from the inoculum (5.7x10^7^ gene copies mL^-1^) to the fermenters (average 1.2x10^7^ gene copies mL^-1^), and to the effluents on sampling days (average 2.2x10^6^ gene copies mL^-1^). Lower copies of *mcrA* genes were seen in CaO₂-treated cultures versus controls, in fermenters (7.8x10^6^ versus 1.6x10^7^ gene copies mL^-1^, respectively, *p* ≤ 0.05) and in the effluents (4.0x10^5^ versus 3.9x10^6^ gene copies mL^-1^, respectively, *p* = 0.089). A direct correlation between *mcrA* gene copy number, the metabolically active methanogens, and CH₄ production had been demonstrated in other studies (Morris et al. 2014, Juottonen etal.,2008), explaining that CH₄ mitigation observed in cultures with CaO₂ addition is probably a consequence of a reduction in the methanogenic community in the system. However, it is important to note that the reduction was not significant between control and CaO_2_ fermenters (*p* ≥ 0.05), and part of the population of this group probably was removed with the effluents.

**Fig. 7:**
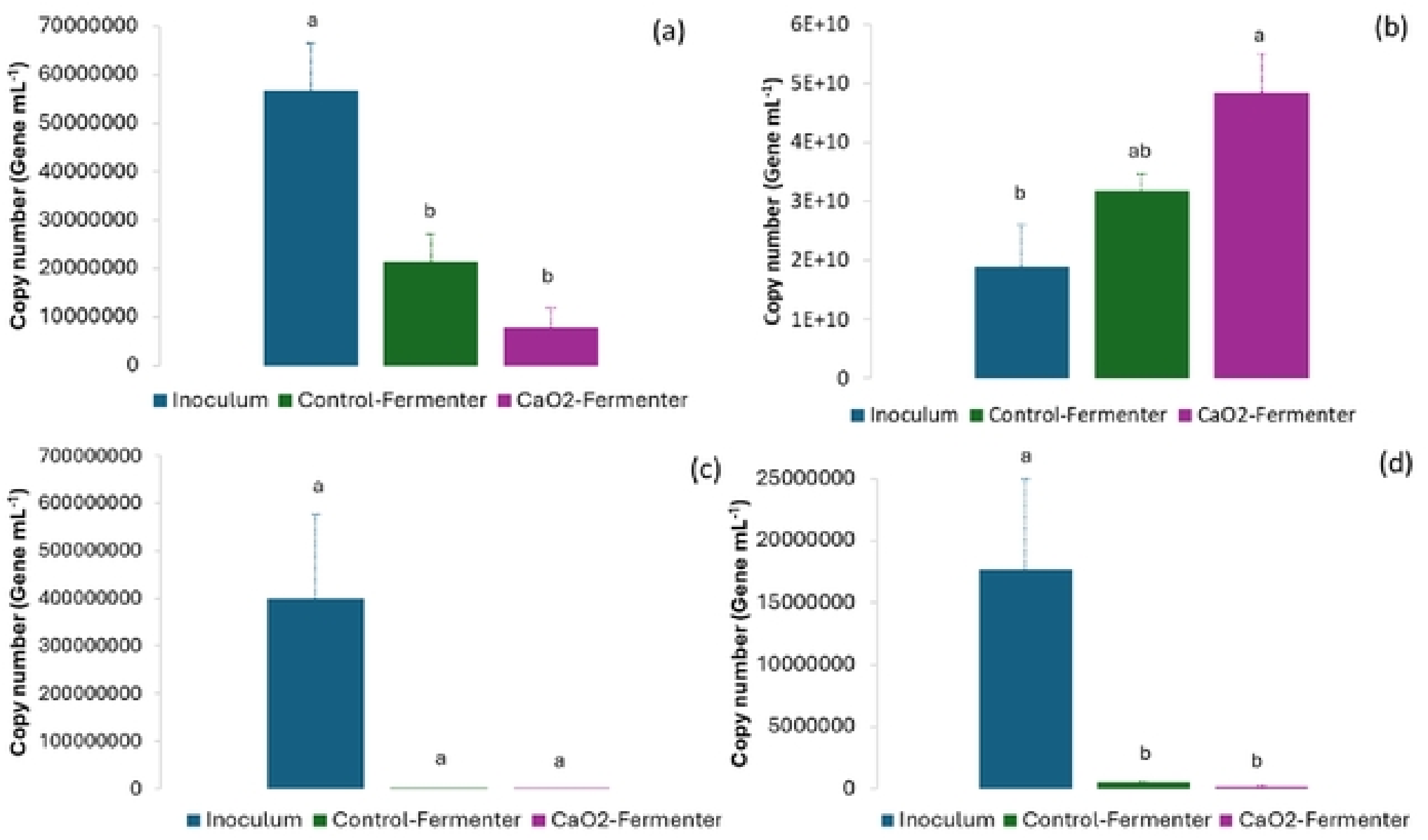
Absolute quantification of (a) Archaea (b) Bacteria (c) Protozoa (d) Fungi in the inoculum, dual-flow continuous culture fermenters and effluents (DFCC). ^a, b^ Conditions means without a common superscript differ (p < 0.05).

Total bacterial gene copy numbers in the fermenters showed a numeric increase from the beginning inoculum (1.9x10^10^ gene copies mL^-1^, Fig. 7b) to the last days of the experiment (average 2.4x10^10^ gene copies mL^-1^); therefore, the DFCC systems potentially promoted the growth of bacterial populations. In the fermenters with CaO₂ addition higher average of bacterial gene copy numbers were seen (4.8x10^10^ gene copies mL^-1^) suggesting the use of the electrons stimulated bacterial cell synthesis thus potentially explaining the decrease in the ammonium concentration and the increase in biogas and H₂ production in these cultures. Marounek et al. (1991) observed an increase in the population of amylolytic and lactic acid-producing and -utilizing bacteria in experiments where the ORP increased to +100 mV with oxygen, explained by the bacteria’s ability to use O₂ and a higher range of ORP tolerance through changes in the fermentation pathways. Similarly, in in vivo experiments using CaO₂ for CH₄ mitigation in beef cattle, an increase in the synthesis of microbial cells, rumen microbial protein, and energy for the host was hypothesized after evidence of a decrease in H₂ production [12].

For protozoa and fungi (Fig. 7c and d), a numeric reduction in gene copy numbers from the inoculum (protozoa: 4.0x10^8^ and fungi: 1.8x10^7^ gene copies mL^-1^) to the fermenters (protozoa: 5.1x10^3^ and fungi: 3.4x10^5^ gene copies mL^-1^) was seen, been statistically significant only for fungi (p ≤ 0.05). Gene copy number related with protozoa and fungi was seen in the effluents (protozoa: 2.3x10^3^ and fungi: 5.4x10^5^ gene copies mL^-1^; p ≥ 0.05) where perhaps the continuous mode reduced these groups due to washout being higher than any increase in these populations.

No statistical difference between the copy numbers of protozoa were observed in control (5.7x10^3^ gene copies mL^-1^) versus CaO₂-treated fermenters (4.5x10^3^ gene copies mL^-1^, p = 0.049), indicating no impact of CaO₂ addition on these populations. Protozoa are important H₂ producers (Liang et al., 2020), supporting the increase in this gas in the treated fermenters. The slight reduction in protozoa gene copy number could be explained by the ORP increase, which, according to Marounek et al. (1991), is inhibitory for rumen oligotrich protozoa.

Fungi quantification showed numerically higher copy numbers in control fermenters (5.2x10^5^ gene copies mL^-1^) in comparison with CaO₂-treated fermenters (1.5x10^5^ gene copies mL^-1^, *p* = 0.02); however, the numbers were higher in effluents than fermenters, demonstrating that a fungi wash-out was potentially affecting the active community in the DFCC. A reduction in fungi copy numbers could also be explained by the increase in the ORP. In experiments of [41] using cysteine hydrochloride to modify the ORP, it was observed that some anaerobic fungi were able to survive to ORP = +50 mV; however, they could not be sustained during subculturing experiments, potentially explaining the effect of CaO₂ in this population. Similarly, the fungi reduction of England et al. (2024) could have been associated with the acetate decrease in treated cultures. Acetate is produced by fungi when it grows together with methanogens as a strategy for higher energy recovery [42].

Changes in the metabolic pathways in rumen ecosystems following the addition of ORAs were evidenced in this experiment. CaO₂ modified the pathway from CH₄ production to synthesis of hydrogen and microbial cells. This could represent valuable benefits for the environment and animal welfare because it allows a daily CH₄ mitigation of up to 73%, with a potential increase in milk and meat production due to the increase in the microbial protein flow and the energy available for the host.

## 5. CONCLUSIONS

- The modes of action of CaO₂ and MgO₂ are similar since both increase the ORP and reduce CH₄ production. However, CaO₂ showed higher CH₄ mitigation potential with longer-term effects. On the other hand, MgO₂ promoted hydrolysis and fermentation, with a reduction in H₂ production up to 77%. The increase in additive application did not promote negative effects in hydrolysis or fermentation, with feed utilization efficiency equivalent to the control and no CH₄ inhibition failure after repeated applications.
- CaO₂ was effective at reducing CH₄ production using grass from all seasons, with no negative impact on digestibility. However, the efficiency of CH₄ mitigation was affected by changes in the lignocellulosic structure of the grass that affected access of the microorganisms to the fermentable material. This opens opportunities to optimize the additive design, taking into consideration variables that impact the grass quality.
- Continuous cultures with CH₄ mitigation using CaO₂ modified the metabolic pathways of the rumen microbial community to produce H₂ and bacterial microbial biomass. These results are positive considering animal productivity because they represent a higher source of energy for the host with potential benefits to increase the animal’s weight, meat, or milk production.

## Funding and acknowledgement

Acknowledgement to Teagasc Animal and Bioscience Research Department, Grange, Co. Meath, Ireland, C15 PW93 for the rumen fluid and Athenry, Co. Galway, H65 R718 for the grass samples. This work was financially supported by Research Ireland (SFI Industry RDI Fellowship Programme, 23/IRDIFB/12145; Frontiers for the Future Award 19_FFP_6746) and GlasPort Bio Ltd. (Galway, Ireland, H91 EFD0).

## References

1. Pubule J, Gancone A, Rosa M, Blumberga D. Sectoral Greenhouse Gas Emission Mitigation Possibilities. Why Broad Spectrum of Indicators is Applied. Energy Procedia. Elsevier Ltd; 2017. pp. 377–381. doi:10.1016/j.egypro.2017.04.015

2. Searchinger T, Herrero M, Yan X, Wang J, Dumas P, Cired U, et al. Opportunities to Reduce Methane Emissions from Global Agriculture Contents. 2021.

3. Lanigan GJ, Donnellan T, Lanigan G, Hanrahan K, Paul C, Shalloo L, et al. An Analysis of Abatement Potential of Greenhouse Gas Emissions in Irish Agriculture 2021-2030 Prepared by the Teagasc Greenhouse Gas Working Group Authors. 2018.

4. Wang Y, Chen K, Yuan S, Liu J, Guo J, Guo Y. Research Progress on Methane Emission Reduction Strategies for Dairy Cows. Dairy. Multidisciplinary Digital Publishing Institute (MDPI); 2025. doi:10.3390/dairy6050048

5. Arndt C, Hristov AN, Price WJ, McClelland SC, Pelaez AM, Cueva SF, et al. Full adoption of the most effective strategies to mitigate methane emissions by ruminants can help meet the 1.5 °C target by 2030 but not 2050. Proc Natl Acad Sci U S A. 2022;119. doi:10.1073/pnas.2111294119

6. Roskam E, Kirwan SF, Kenny DA, O’Donnell C, O’Flaherty V, Hayes M, et al. Effect of brown and green seaweeds on diet digestibility, ruminal fermentation patterns and enteric methane emissions using the rumen simulation technique. Frontiers in Animal Science. 2022;3. doi:10.3389/fanim.2022.1021631

7. Roque BM, Venegas M, Kinley RD, De Nys R, Duarte TL, Yang X, et al. Red seaweed (Asparagopsis taxiformis) supplementation reduces enteric methane by over 80 percent in beef steers. PLoS One. 2021;16. doi:10.1371/journal.pone.0247820

8. McGurrin A, Maguire J, Tiwari BK, Garcia-Vaquero M. Anti-methanogenic potential of seaweeds and seaweed-derived compounds in ruminant feed: current perspectives, risks and future prospects. Journal of Animal Science and Biotechnology. BioMed Central Ltd; 2023. doi:10.1186/s40104-023-00946-w

9. A. Romero-Perez, E. K. Okine, S. M. McGinn. The potential of 3-nitrooxypropanol to lower enteric methane emissions from beef cattle. J Anim Sci. 2014;92: 4682–4693. 10.2527/jas.2014-7573

10. Costigan H, Shalloo L, Egan M, Kennedy M, Dwan C, Walsh S, et al. The effect of twice daily 3-nitroxypropanol supplementation on enteric methane emissions in grazing dairy cows. J Dairy Sci. 2024;107: 9197–9208. doi:10.3168/jds.2024-24772

11. Graham A, Thorn C, McDonagh M, O’Donnell C, Nolan S, Kirwan SF, et al. Development and in-vitro assessment of novel oxygen-releasing feed additives to reduce enteric ruminant methane emissions. Science of the Total Environment. 2025;963. doi:10.1016/j.scitotenv.2024.177598

12. Roskam E, Kenny DA, Kelly AK, O’Flaherty V, Waters SM. Dietary supplementation with calcium peroxide improves methane mitigation potential of finishing beef cattle. Animal. 2024;18. doi:10.1016/j.animal.2024.101340

13. O’Donnell C, Thorn C, Roskam E, Friel R, Kirwan SF, Waters SM, et al. Novel oxidising feed additives reduce in vitro methane emissions using the rumen simulation technique. Science of the Total Environment. 2024;926. doi:10.1016/j.scitotenv.2024.171808

14. Huang Y, Marden JP, Julien C, Bayourthe C. Redox potential: An intrinsic parameter of the rumen environment. J Anim Physiol Anim Nutr (Berl). 2018;102: 393–402. doi:10.1111/jpn.12855

15. Beauchemin KA, Ungerfeld EM, Eckard RJ, Wang M. Review: Fifty years of research on rumen methanogenesis: Lessons learned and future challenges for mitigation. Animal. Cambridge University Press; 2020. pp. S2–S16. doi:10.1017/S1751731119003100

16. Pérez-Vila S, Fenelon MA, O’Mahony JA, Gómez-Mascaraque LG. Extraction of plant protein from green leaves: Biomass composition and processing considerations. Food Hydrocolloids. Elsevier B.V.; 2022. doi:10.1016/j.foodhyd.2022.107902

17. Hearn C, Egan M, Lynch MB, Tubritt T, O’Leary M, Geoghegan A, et al. Utilising commercial farm grass growth data to evaluate long-term dry matter production of perennial ryegrass varieties. Irish Journal of Agricultural and Food Research. 2023. doi:10.15212/ijafr-2023-0102

18. Ungerfeld E, Newbold J. Engineering Rumen Metabolic Pathways: Where We Are, and Where Are We Heading. Ungerfeld EM, Newbold CJ, editors. Frontiers Media SA; 2018. doi:10.3389/978-2-88945-426-6

19. Wang Z, Jiang Y, Wang S, Zhang Y, Hu Y, Hu Z hu, et al. Impact of total solids content on anaerobic co-digestion of pig manure and food waste: Insights into shifting of the methanogenic pathway. Waste Management. 2020;114: 96–106. doi:10.1016/j.wasman.2020.06.048

20. APHA/AWWA/WEF. Standard methods for the examination of water and wastewater. 22nd ed. Association WAPH, editor. Études Rabelaisiennes. 2012. doi:10.1021/ed076p1069.2

21. Buchanan ID, Nicell JA. Model Development for Horseradish Peroxidase Catalyzed Removal of Aqueous Phenol. Biotechnol Bioeng. 1997;54: 251–261.

22. Smith PE, Waters SM, Gómez Expósito R, Smidt H, Carberry CA, McCabe MS. Synthetic Sequencing Standards: A Guide to Database Choice for Rumen Microbiota Amplicon Sequencing Analysis. Front Microbiol. 2020;11. doi:10.3389/fmicb.2020.606825

23. Denman SE, McSweeney CS. Development of a real-time PCR assay for monitoring anaerobic fungal and cellulolytic bacterial populations within the rumen. FEMS Microbiol Ecol. 2006;58: 572–582. doi:10.1111/j.1574-6941.2006.00190.x

24. Denman SE, Tomkins NW, McSweeney CS. Quantitation and diversity analysis of ruminal methanogenic populations in response to the antimethanogenic compound bromochloromethane. FEMS Microbiol Ecol. 2007;62: 313–322. doi:10.1111/j.1574-6941.2007.00394.x

25. Sylvester JT, Karnati SKR, Yu Z, Newbold CJ, Firkins JL. Evaluation of a real-time PCR assay quantifying the ruminal pool size and duodenal flow of protozoal nitrogen. J Dairy Sci. 2005;88: 2083–2095. doi:10.3168/jds.S0022-0302(05)72885-X

26. Pinheiro J. nlme: Linear and nonlinear mixed effects models. 2011.

27. Venables W, Ripley BD. Modern applied statistics with S. 4th ed. Springer Science \& Business Media; 2002. Available: https://www.stats.ox.ac.uk/pub/MASS4/

28. Colas V, Barre P, van Parijs F, Wolters L, Quitté Y, Ruttink T, et al. Seasonal Differences in Structural and Genetic Control of Digestibility in Perennial Ryegrass. Front Plant Sci. 2022;12. doi:10.3389/fpls.2021.801145

29. Ann Liebert M, James Waite A, Bonner JS, Autenrieth R. Kinetics and Stoichiometry of Oxygen Release from Solid Peroxides. Environ Eng Sci. 1999;16.

30. Xu Y, He Z. Enhanced volatile fatty acids accumulation in anaerobic digestion through arresting methanogenesis by using hydrogen peroxide. Water Environment Research. 2021;93: 2051–2059. doi:10.1002/wer.1575

31. Ungerfeld EM. Shifts in metabolic hydrogen sinks in the methanogenesis-inhibited ruminal fermentation: A meta-analysis. Front Microbiol. 2015;6: 1–17. doi:10.3389/fmicb.2015.00037

32. Broucek J. Methane abatement strategies based on genetics and dietary manipulation of ruminants: a review. Archivos de zootecnia. 2018;67: 448–458.

33. Eugène M, Klumpp K, Sauvant D. Methane mitigating options with forages fed to ruminants. Grass and Forage Science. Blackwell Publishing Ltd; 2021. pp. 196–204. doi:10.1111/gfs.12540

34. Nunes HPB, Maduro Dias CSAM, Vouzela CM, Borba AES. Seasonal Effect of Grass Nutritional Value on Enteric Methane Emission in Islands Pasture Systems. Animals. 2023;13. doi:10.3390/ani13172766

35. Liang J, Nabi M, Zhang P, Zhang G, Cai Y, Wang Q, et al. Promising biological conversion of lignocellulosic biomass to renewable energy with rumen microorganisms: A comprehensive review. Renewable and Sustainable Energy Reviews. 2020;134: 110335. doi:10.1016/j.rser.2020.110335

36. Martins LF, Cueva SF, Lage CFA, Ramin M, Silvestre T, Tricarico J, et al. A meta-analysis of methane-mitigation potential of feed additives evaluated in vitro. J Dairy Sci. 2024;107: 288–300. doi:10.1016/S0022-0302(23)00819-6

37. Wang K, Xiong B, Zhao X. Could propionate formation be used to reduce enteric methane emission in ruminants? Science of the Total Environment. Elsevier B.V.; 2023. doi:10.1016/j.scitotenv.2022.158867

38. Spirito CM, Richter H, Rabaey K, Stams AJM, Angenent LT. Chain elongation in anaerobic reactor microbiomes to recover resources from waste. Curr Opin Biotechnol. 2014;27: 115–122. doi:10.1016/j.copbio.2014.01.003

39. Hungate RE. A Roll Tube Method for Cultivation of Strict Anaerobes. Methods in microbiology. Academic Press; 1969. pp. 117–132.

40. Reichl JR, Baldwin RL. Rumen Modeling: Rumen Input-Output Balance Models. J Dairy Sci. 1975;58: 879–890. doi:10.3168/jds.S0022-0302(75)84652-2

41. England EE, Pratt CJ, Elshahed MS, Youssef NH. Evaluating the impact of redox potential on the growth capacity of anaerobic gut fungi. FEMS Microbes. 2024;5. doi:10.1093/femsmc/xtae033

42. Bauchop T, Mountfort DO. Cellulose fermentation by a rumen anaerobic fungus in both the absence and the presence of rumen methanogens. Appl Environ Microbiol. 1981;42: 1103– 1110.

